# Duplex DNA converts an antiviral reverse transcriptase into a dGTPase-RNase

**DOI:** 10.64898/2026.12.28.777044

**Authors:** Yushan Xia, Hua Qi, Xin-Yi Song, Xin-Yang Wei, Jun-Tao Zhang, Wenao Hu, Wan-Ting Wei, Yu-Jun Liu, Ning Jia

## Abstract

Defense-associated reverse transcriptases (DRTs) generate diverse DNA products for antiphage defense^1, 2^, yet how these DNA products are coupled to immunity remains largely unexplored. Here, we show DRT3, comprising two phylogenetically distinct reverse transcriptases (DRT3A and DRT3B) and a non-coding RNA^1^, protects bacteria through intracellular dGTP depletion and RNA cleavage via abortive infection. A phage-encoded RNA chaperone-like protein directly binds and activates DRT3. DRT3A and DRT3B independently synthesize complementary poly(GT) and poly(AC) single-stranded DNAs through ncRNA-templated and protein-templated mechanisms, respectively, which assemble into duplex DNA. Rather than functioning as an antiviral molecule, the duplex DNA acts as an allosteric switch that converts DRT3B from a reverse transcriptase into a dGTPase and GG-preferring RNase, resulting in intracellular dGTP depletion and RNA degradation. Cryo-EM structures in resting, elongation-intermediate, nucleotide-bound pre-activated and duplex DNA-activated states reveal conformational rearrangements upon duplex formation and an overlapping catalytic site for dGTP hydrolysis and RNA cleavage at the DRT3B interface. We further identify two routes of phage escape that prevent DRT3 activation or counteract its effector activities by restoring dGTP levels and inhibiting RNase activity. Together, our findings establish duplex DNA as an allosteric switch that reprograms bacterial reverse transcriptases beyond their canonical role in DNA synthesis.

## Introduction

Reverse transcriptases (RTs) synthesize DNA from RNA templates and have recently emerged as key components of bacterial antiviral immunity^1–5^. Among them, defense-associated reverse transcriptases (DRTs), encoded within genomic defense islands, constitute a widespread class of antiphage systems classified into three major classes^1,2^. Class 1 DRTs typically contain an αRep domain and include systems capable of template-independent DNA synthesis, whereas Class 2 DRTs are associated with structured non-coding RNAs (ncRNAs) and perform ncRNA-templated DNA synthesis. Class 3 DRTs are frequently linked to predicted enzymatic effectors^1, 2^. Although DNA synthesis is conserved among DRTs, the functions of their DNA products remain poorly understood. In characterized examples, DRT2 reconstructs the coding sequence of the toxic membrane-targeting protein Neo^6–9^, DRT9 synthesizes poly(A)-rich DNA that sequesters phage SSB proteins^10, 11^, and DRT4 uses newly synthesized DNA to activate an intrinsic RNase^12–14^. Thus, reverse-transcribed DNA can either act directly against phages or activate antiviral effectors.

DRT3 is unique among the characterized DRT systems because it encodes two phylogenetically distinct reverse transcriptases together with an ncRNA. DRT3A belongs to UG3 within the Class 2 family, whose members typically catalyzes ncRNA-templated cDNA synthesis^6–11, 15, 16^, whereas DRT3B belongs to UG8 within the Class 1 family, whose members typically mediate nucleic acid-independent cDNA synthesis^12, 13, 17–23^. This unusual organization suggests that DRT3 integrates two fundamentally distinct modes of DNA synthesis within a single defense system. To understand how the DRT3 system defends against phages, we sought to investigate how the two reverse transcriptases cooperate, how phage infection activates the system, and how the resulting DNA products are converted into antiviral defense.

Here, we show that DRT3 generates duplex DNA through complementary ncRNA- and protein-templated synthesis. Rather than acting as an antiviral effector, this duplex DNA serves as an allosteric switch that converts DRT3B into a dual-function dGTPase and GG-preferring RNase, triggering abortive infection. We further identify two routes of phage escape that prevent DRT3 activation or counteract its effector activities, revealing an unexpected link between reverse transcription, enzymatic reprogramming and phage counter-defence.

## Results

### DRT3 confers antiphage immunity and synthesizes complementary DNA strands

To investigate the mechanism of the DRT3-mediated antiphage defense, we focused on the DRT3 system from *Escherichia coli* ECOR12^1^, which comprises a Class 2 UG3 reverse transcriptase (DRT3A), a Class 1 UG8 reverse transcriptase (DRT3B) and an ncRNA (Fig. 1a). Expression of the complete *drt3* locus in *E. coli* MG1655 conferred broad antiphage immunity, reducing the efficiency of plating (EOP) by approximately 10-fold to 10⁶-fold (Fig. 1a). Mutation of the conserved catalytic residues in either reverse transcriptase (DRT3A^YVAA^: D197A/D198A; DRT3B^YVAA^: D278A/D279A) or deletion of the ncRNA abolished antiphage activity (Fig. 1b), consistent with previous reports^1, 24, 25^. DRT3 did not affect phage adsorption but markedly suppressed phage replication and burst size (Fig. 1c and Extended Data Fig. 1a). DRT3 protected bacterial growth at low multiplicities of infection (MOIs), whereas infection at high MOI resulted in a pronounced loss of colony-forming ability, with CFUs decreasing by up to four orders of magnitude within 60 min (Fig. 1d and Extended Data Fig. 1b). These observations are consistent with DRT3-mediated abortive infection, whereby infected cells undergo growth arrest or cell death to restrict phage spread and thereby protect the bacterial population^26^.

**Fig. 1.**
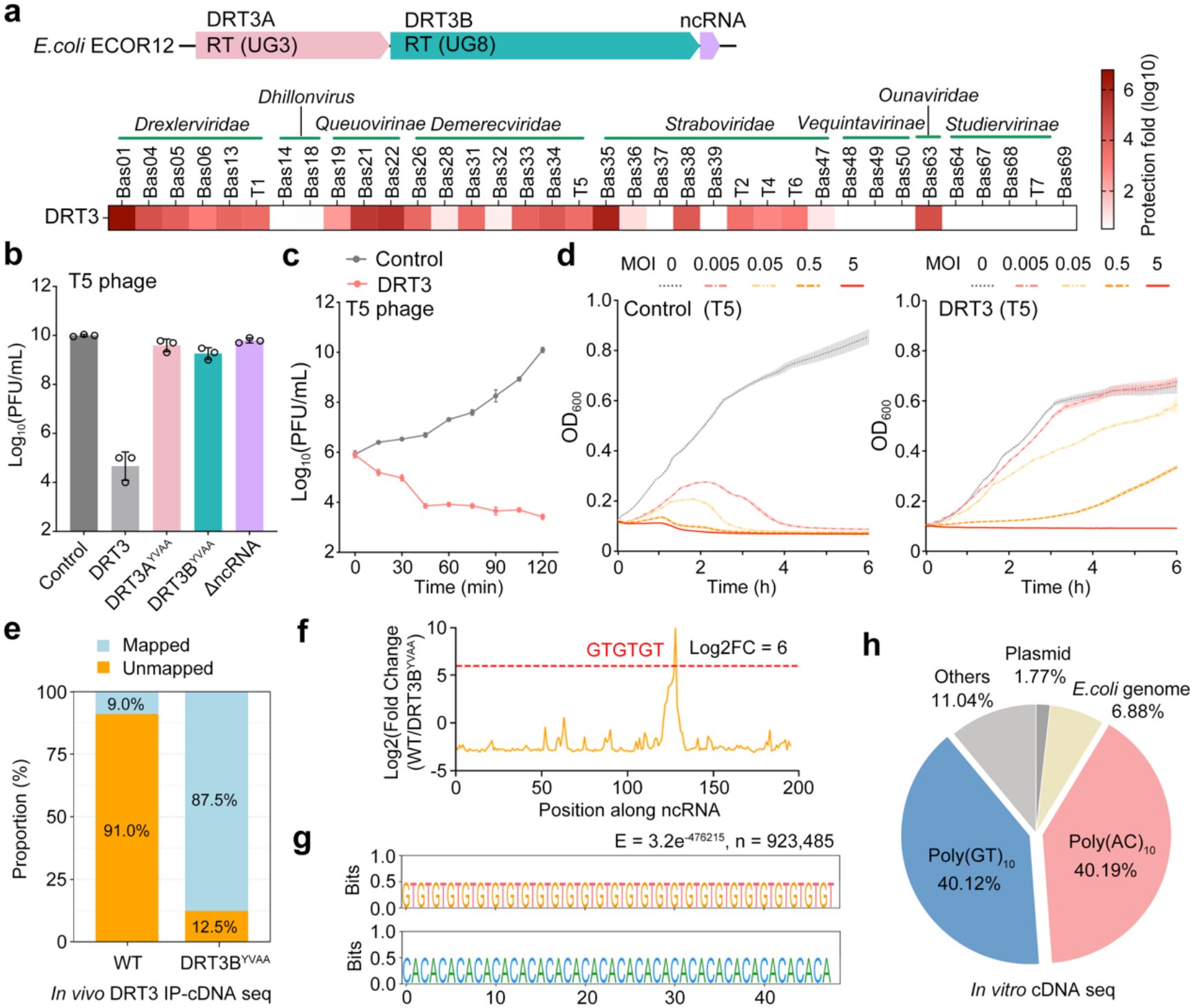
DRT3 syntheiszes complentary DNA and protects bacteria against phage infection through abortive infection. **a**, Genetic organization of the *drt3* locus from *E. coli* ECOR12, comprising two reverse transcriptases (*drt3A* and *drt3B*) and a downstream non-coding RNA (ncRNA). Antiphage activity against diverse *E. coli* phages was assessed by efficiency of plating (EOP) assays. **b**, Antiphage activities of wild-type DRT3 and the indicated mutants, determined by plaque-forming units (PFU ml⁻¹). **c**, One-step growth curves of phage T5 during infection of *E. coli* cells carrying the empty vector or the DRT3 system.. **d**, Growth curves of *E. coli* MG1655 carrying the empty vector or the DRT3 system following infection with phage T5 at the indicated multiplicities of infection (MOIs). **e**, Percentage of unmapped cDIP–seq reads from wild-type (WT) DRT3 and the catalytically inactive DRT3B^YVAA^ mutant. **f**, Distribution of mapped positions of 6-mer fragments derived from unmapped cDIP–seq reads aligned to the ncRNA locus. The predominant peak corresponds to the ACACAC template sequence. **g**, De novo motif analysis of unmapped cDIP–seq reads, identifying enriched poly(AC) and poly(GT) repeat motifs. *E*, motif enrichment E-value; *n*, number of contributing sites. **h**, Distribution of Illumina sequencing reads from *in vitro* DNA synthesis products generated by the DRT3–ncRNA complex. Data in b–d are mean ± s.d. from three independent biological replicates.

Given that DRT3 is a reverse transcriptase system, we next sought to characterize its associated nucleic acid products. We purified the DRT3 complex from *E. coli* using a C-terminally Strep-tagged DRT3A, which retained antiphage activity (Extended Data Fig. 1c, d). Size-exclusion chromatography and RNA immunoprecipitation sequencing (RIP-seq) showed that DRT3A, DRT3B and the downstream ncRNA assemble into a stable ribonucleoprotein complex (Extended Data Fig. 1e, f). cDNA immunoprecipitation sequencing (cDIP-seq) revealed a substantial enrichment of unmapped reads in the wild-type complex relative to the catalytically inactive DRT3B^YVAA^ mutant (Fig. 1e). Sequence analysis identified highly enriched poly(GT) and poly(AC) repeats, with the GTGTGT motif complementary to the ACACAC region of the ncRNA (Fig. 1f, g). Consistent with recent studies^24, 25^, purified DRT3 synthesized repetitive DNA *in vitro* in the absence of exogenous primers, with poly(AC) and poly(GT) repeats each accounting for approximately 40% of the total sequencing reads (Fig. 1h and Extended Data Fig. 1g). The remaining reads partially mapped to the *E. coli* genome or expression plasmid, suggesting that they may arise from residual nucleic acids co-purifying with the DRT3 complex. Strand-specific southern blot analysis confirmed the presence of both DNA strands, and reactions containing only dATP and dCTP or dGTP and dTTP supported DNA synthesis, albeit at lower yields than reactions containing all four dNTPs (Extended Data Fig. 1h, i). Together, these results show that DRT3 synthesizes complementary poly(GT) and poly(AC) DNA strands and confers antiphage immunity through abortive infection.

### Structural basis for complementary poly(GT) and poly(AC) DNA synthesis

To investigate the molecular insights of DRT3-mediated DNA synthesis, we determined the cryo-EM structure of the DRT3 complex in the absence of exogenous dNTPs at 2.81 Å resolution (Fig. 2a, b and Extended Data Fig. 2, left panel). DRT3 adopts a two-layered hexamer with a 6:6:6 stoichiometry of DRT3A, DRT3B and ncRNA, with each protomer comprising one DRT3A–ncRNA complex and one DRT3B (Fig. 2a-e), consistent with recent reported *Escherichia coli* GF3-3 DRT3^24^. The hexamer is stabilized by DRT3B trimerization, extensive DRT3A–DRT3B interactions and three inter-layer DRT3B–DRT3B′ interfaces (Extended Data Fig. 3a– c). Mutations disrupting the DRT3B trimer interface (E172A/R173A), the DRT3A– DRT3B interfaces (E105A, K143A, S479A and K487A), or the inter-layer DRT3B– DRT3B′ interface (R209A and N583A) abolished or markedly impaired antiphage activity (Extended Data Fig. 3d), demonstrating that hexamer assembly is essential for DRT3-mediated immunity.

**Fig. 2.**
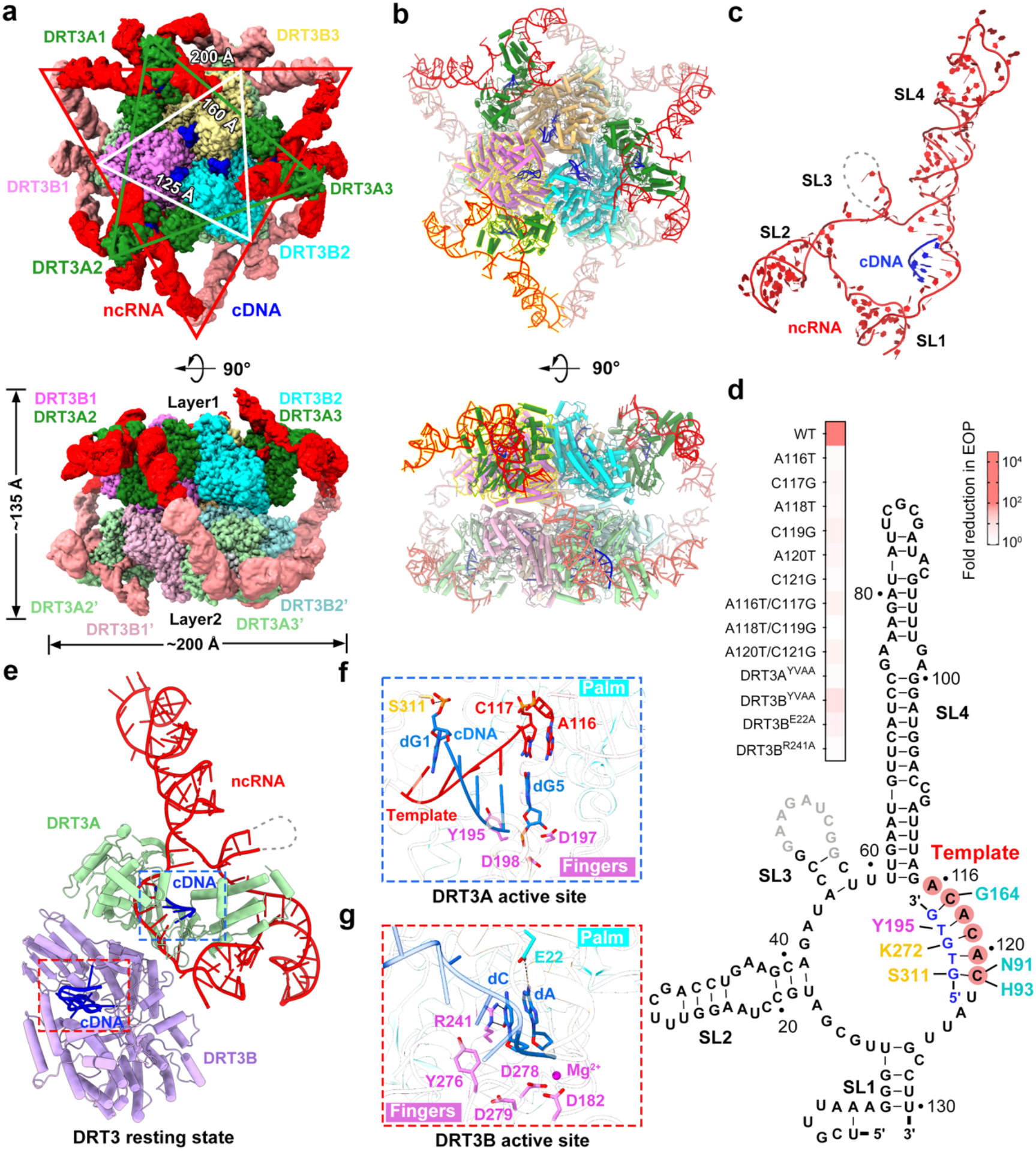
Cryo-EM structure of the resting DRT3–ncRNA complex. **a**, **b**, Surface (**a**) and ribbon (**b**) representations of the 2.81 Å cryo-EM structure of the DRT3–ncRNA hexamer in the resting state. **c**, Structure of the DRT3-associated ncRNA. **d**, Schematic of the ncRNA secondary structure, showing four stem-loops (SL1–SL4) and DRT3A–ncRNA interactions; inset shows the effects of mutations in the ncRNA template sequence and in functional residues on DRT3 antiphage activity. **e**, Structure of the resting 1:1:1 DRT3A–DRT3B–ncRNA protomer. **f**, Close-up view of the DRT3A catalytic site showing ncRNA-templated poly(GT) DNA synthesis. **g**, Close-up view of the DRT3B catalytic site showing protein-templated poly(AC) DNA synthesis.

Structural analysis revealed distinct DNA synthesis intermediates in the two RT active sites. DRT3A adopts a canonical RT fold, with its associated ncRNA wrapping around the thumb domain, closely resembling the group II intron RT from *Geobacillus stearothermophilus* (PDB 6AR3)^27, 28^ (Fig. 2e and Extended Data Fig. 4a). A 5-nt poly(GT) product is resolved in its catalytic pocket, paired with the ACACAC template region of the ncRNA (Fig. 2d-f). In contrast, DRT3B lacks an RNA template and contains a C-terminal helical domain resembling that of the abortive infection RT AbiK^18^ (Fig. 2e and and Extended Data Fig. 4b). Further structural analysis revealed two distinct mechanisms of DNA synthesis, consistent with two recent independent studies^24, 25^. In DRT3A, the poly(GT) strand is extended using the ncRNA as a template, with A116 directing dTTP incorporation and S311 anchoring its 5′ end (Fig. 2f and Extended Data Fig. 4c). In DRT3B, E22 recognizes the terminal adenine through hydrogen bonding with its N6 amino group, whereas R241 interacts with the following cytosine through its Watson–Crick edge, directing dATP and dCTP incorporation, respectively, without an external nucleic acid template (Fig. 2g and Extended Data Fig. 4d). Mutations in the ncRNA template or the DRT3B nucleotide-recognition residues (E22A and R241A) impaired DNA synthesis and antiphage activity (Fig. 2d and Extended Data Fig. 4e). Together, these findings reveal two distinct DNA synthesis mechanisms within DRT3: canonical ncRNA-templated synthesis by DRT3A and protein-templated synthesis by DRT3B, in which protein residues, rather than a nucleic acid template, determine nucleotide selection.

### Duplex DNA formation releases the poly(AC) strand from DRT3B

To investigate DRT3-mediated DNA synthesis, we determined cryo-EM structures of the complex incubated with dNTPs. Three-dimensional classification resolved an elongation-intermediate at 2.97 Å (Fig. 3a and Extended Data Fig. 2, right panel) and a duplex DNA-activated state (hereafter referred to as the active state based on functional analyses below) at 2.92 Å (Fig. 3b and Extended Data Fig. 2, right panel). Compared with the resting state, the elongation intermediate closely resembles the resting structure (RMSD = 0.527 Å, Extended Data Fig. 4f), except that the poly(GT) strand is extended from five nucleotides (GTGTG) to six nucleotides (GTGTGT) (Fig. 3c), with an incoming dATP positioned in the DRT3B active site (Fig. 3d). The adenine base of dATP is specifically recognized by E22, consistent with its role in nucleotide selection during protein-templated DNA synthesis (Fig. 3d), indicating that DNA synthesis continues in this intermediate state. In contrast, the active state undergoes extensive conformational rearrangements (RMSD = 4.813 Å, Extended Data Fig. 4g), in which the poly(AC) strand is released from the DRT3B catalytic pocket and anneals with the protruding 5′ end of the poly(GT) strand, while the 3′ end of poly(GT) remains paired with the ncRNA template in DRT3A (Fig. 3e). Despite its release from the catalytic pocket, the 5′ end of poly(AC) remains covalently linked to Y666 through a phosphotyrosyl bond, consistent with protein-primed DNA synthesis (Fig. 3e and Extended Data Fig. 4h). Substitution of Y666 with phenylalanine abolished antiphage activity, confirming the essential role of protein priming in DRT3 function (Extended Data Fig. 4i).

**Fig. 3.**
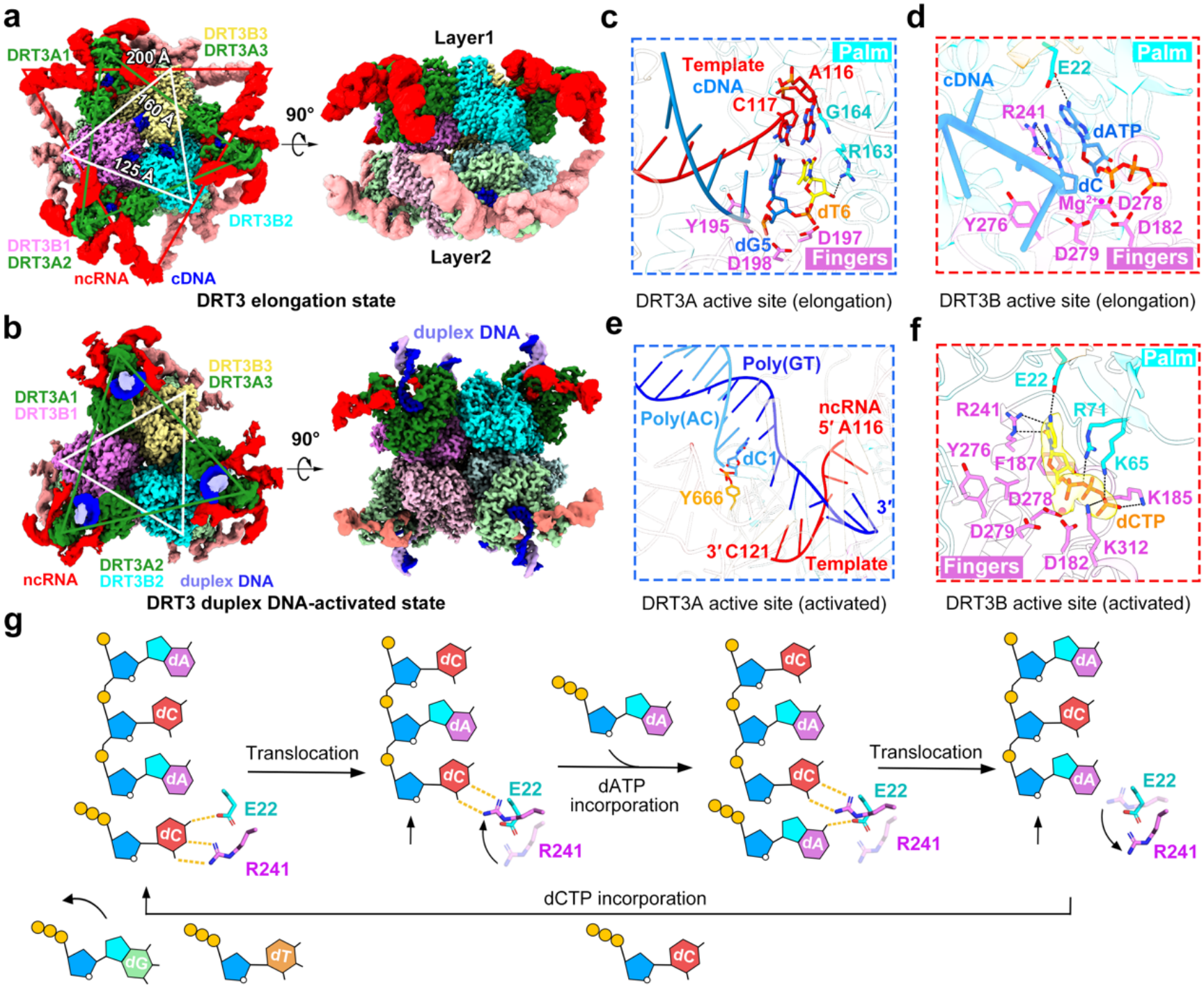
Structural basis of duplex DNA formation and DRT3 activation.. **a**, Surface representations of the 2.97 Å cryo-EM structure of the DRT3 elongation intermediate state after incubation with dNTPs. **b**, Surface representations of the 2.92 Å cryo-EM structure of the DRT3 duplex DNA-activated state after incubation with dNTPs. **c**, Close-up view of the DRT3A catalytic site showing ncRNA-templated poly(GT) DNA elongation synthesis in the elongation intermediate state. **d**, Close-up view of the DRT3B catalytic site showing protein-templated dATP incorporation in the elongation intermediate state. **e**, Close-up view of the Y666-linked, protein-primed poly(AC) DNA and the resulting duplex DNA. **f**, Close-up view of the dCTP-bound DRT3B catalytic site in the duplex DNA-activated state. **g**, Model of DRT3B-mediated nucleotide selection and alternating dATP and dCTP incorporation during poly(AC) synthesis.

We next examined nucleotide recognition in the DRT3B catalytic pocket during poly(AC) synthesis. In the duplex DNA-activated state, the nucleotide density is best fitted by dCTP, whose cytosine base forms three hydrogen bonds with E22 and R241 (Fig. 3f). This differs from the elongation intermediate, where the incoming dATP is recognized by E22 through a single hydrogen bond (Fig. 3d). In the resting state, E22 and R241 recognize dATP and dCTP through one and two hydrogen bonds, respectively (Fig. 2g). Based on these structures, we propose a model for protein-primed poly(AC) synthesis. Initially, E22 and R241 stabilize the terminal dCTP through three hydrogen bonds. Following nucleotide incorporation and translocation, the incorporated cytosine is recognized by R241, while E22 recognizes the incoming dATP. Subsequent incorporation and translocation reposition the nascent DNA strand for alternating dATP and dCTP incorporation, driving poly(AC) synthesis (Fig. 3g). Thus, E22 and R241 function as protein-based nucleotide selectors, replacing the conventional nucleic acid template during DRT3B-mediated DNA synthesis.

### Phage RNA chaperone-like protein directly activates DRT3

To identify the phage trigger of DRT3, we isolated escape mutants by challenging DRT3-expressing *E. coli* MG1655 with T5 or Bas63 phages (Fig. 4a and b). Whole-genome sequencing identified mutations in the hypothetical protein Bas63-088 in Bas63 escape mutants and the 5′-deoxynucleotidase Dmp in T5 escape mutants (Fig. 4b). Co-expression experiments showed that wild-type Bas63-088 induced approximately 10³-fold cell death in DRT3-containing cells, whereas its escape variants failed to trigger cytotoxicity (Fig. 4c). In contrast, neither wild-type nor mutant Dmp activated DRT3 (Extended Data Fig. 5a). However, expression of wild-type Dmp in host cells restored DRT3-mediated resistance against the corresponding Dmp escape phage (Fig. 4d), identifying Dmp as a determinant of phage escape rather than a DRT3 activator. AlphaFold3 prediction and DALI analysis revealed that Bas63-088 adopts an Hfq-like RNA chaperone fold, with escape mutations clustering on a positively charged surface predicted to mediate nucleic acid binding (Extended Data Fig. 5b, c). Pull-down assays showed that Bas63-088 associates with the DRT3–ncRNA complex independently of dNTPs (Extended Data Fig. 5d). Consistently, co-immunoprecipitation confirmed the interaction *in vivo* (Fig. 4e), and MST and ITC assays demonstrated high-affinity binding of wild-type Bas63-088 but not the escape variant R94C, which carries a mutation in the predicted RNA-binding surface (Fig. 4f and Extended Data Fig. 5e, f). These results suggest that Bas63-088 directly recognizes the DRT3 ribonucleoprotein complex, potentially through its ncRNA.

**Fig. 4.**
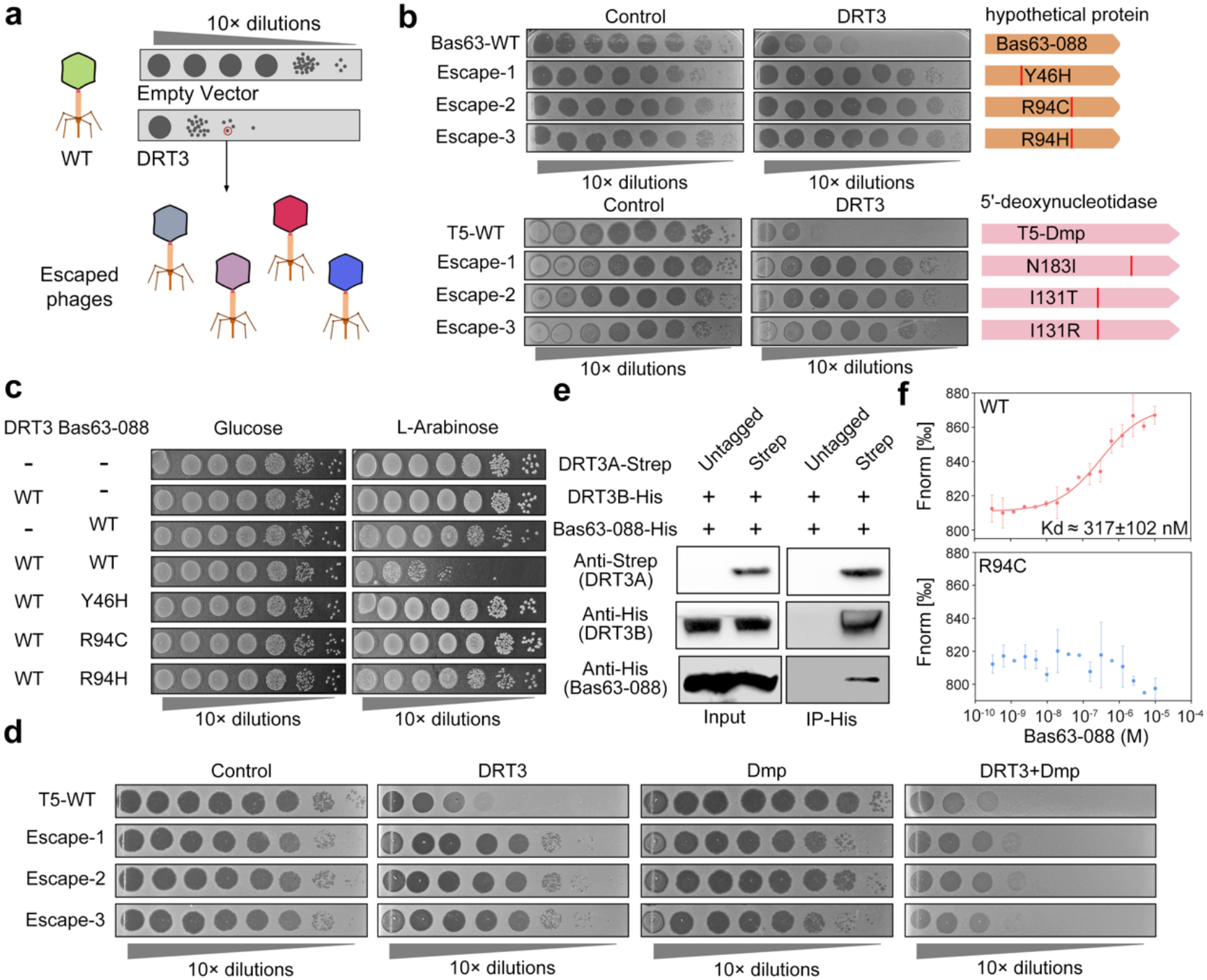
Phage RNA chaperone-like protein activates DRT3-mediated immunity. **a**, Isolation of phage escape mutants by serial dilution plaque assays. **b**, Antiphage activities of the isolated escape mutants against the DRT3 system, determined by serial dilution plaque assays. **c**, Serial dilution growth assays of *E. coli* cells carrying the DRT3 system together with the indicated phage proteins expressed from an arabinose-inducible promoter. **d**, Effects of *dmp* complementation on DRT3-mediated antiphage defense. *E. coli* MG1655 cells expressing DRT3 alone or together with wild-type T5 *dmp* were challenged with wild-type T5 or the indicated dmp escape mutant. Data are representative of two independent experiments. **e**, Immunoprecipitation of DRT3B-His or Bas63-088-His from cells producing DRT3A-Strep, probed for DRT3B or Bas63-088 using the His tag. **f**, Microscale thermophoresis (MST) analysis of the interaction between the DRT3 complex and wild-type Bas63-088 or the Bas63-088^R94C^ mutant. Fluorescently labeled DRT3 complex was titrated with increasing concentrations of wild-type Bas63-088 or Bas63-088^R94C^. Wild-type Bas63-088 bound DRT3 with high affinity, whereas the R94C mutant showed no detectable binding. Data are mean ± s.d. from n = 2 independent experiments. For fig. b-e, images are representative of two independent experiments with similar results.

To investigate DRT3 activation, we determined cryo-EM structures of the complex incubated with dNTPs and Bas63-088. Three-dimensional classification resolved an elongation intermediate at 2.83 Å, a nucleotide-bound pre-activated state at 2.86 Å and a duplex DNA-activated state at 3.54 Å (Extended Data Fig. 6 and 7a). Although no density corresponding to Bas63-088 was observed, most of the ncRNA became flexible and unresolved, even in the elongation intermediate, in which it was well resolved without Bas63-088 (Fig. 3a). This suggests that Bas63-088 interacts with and remodels the DRT3–ncRNA complex. The nucleotide-bound pre-activated state adopts an intermediate conformation, distinct from both the elongation intermediate and duplex DNA-activated states (RMSD = 0.898 and 0.884 Å, respectively; Extended Data Fig. 7b, c). Notably, the loop that restrains the 5′ end of poly(GT) in the resting state becomes disordered, allowing the strand to adopt a conformation resembling that in the duplex DNA-activated state (Extended Data Fig. 7d). Together, these observations suggest that Bas63-088 promotes conformational remodeling of the DRT3–ncRNA complex, potentially facilitating poly(GT) release and subsequent annealing with the complementary poly(AC) strand to promote DRT3 activation.

### Duplex DNA formation activates DRT3 dGTPase activity

In the Bas63-088-treated complex, well-defined nucleotide densities were observed at the three interfaces between adjacent DRT3B subunits, although no density corresponding to Bas63-088 was resolved (Fig. 5a and Extended Data Fig. 7e). This pocket contains a conserved HD catalytic motif characteristic of nucleotide hydrolases (Extended Data Fig. 7f). Consistently, mass spectrometry revealed substantial enrichment of dGTP in the Bas63-088-treated complex compared with the untreated complex (Extended Data Fig. 8a and b). H193, R209 and Y211 surround the bound nucleotide at the DRT3B interfactes and contact its base and ribose moieties (Fig. 5a). However, the triphosphate density was insufficiently resolved for unambiguous assignment, and we therefore modeled only the guanine moiety. Notably, this pocket also supports RNA cleavage (see below), raising the possibility that RNA substrates occupy the same site. Substitution of the conserved H193, R209 and D219 with alanine abolished antiphage activity (Fig. 5b), suggesting a role for this pocket in antiphage defense. Indeed, purified DRT3 released phosphate when incubated with all four dNTPs but showed little activity toward individual dNTPs. This activity is abolished by the R209A mutation (Extended Data Fig. 8c), implicating the DRT3B interface pocket, rather than the RT active site in nucleotide hydrolysis. Because all four dNTPs are also required for DNA synthesis, we then asked whether DNA synthesis activates nucleotide hydrolysis. DRT3 was first incubated with all four dNTPs to allow duplex DNA synthesis, repurified to remove unbound nucleotides, and then assayed against individual dNTPs. Under these conditions, DRT3 preferentially hydrolyzed dGTP, with only weak activity toward other nucleotides (Fig. 5c and Extended Data Fig. 8d). Notably, R209A and D219A abolished this activity without affecting the complex assembly or DNA synthesis (Fig. 5d and Extended Data Fig. 8e–g) , further confirming that dGTP hydrolysis occurs at the nucleotide-binding pocket formed at the interface between DRT3B protomers rather than at the RT active site. To further identify the reaction products, we analyzed the hydrolysis products by anion-exchange chromatography. The major product was deoxyguanosine (dG), with a minor fraction corresponding to dGDP, whereas R209A mutation abolished dG production (Fig. 5e). Together, these results show that duplex DNA synthesis activates a previously unrecognized dGTPase activity at the DRT3B interprotomer interface, distinct from the reverse transcriptase activity of the RT catalytic pocket.

**Fig. 5.**
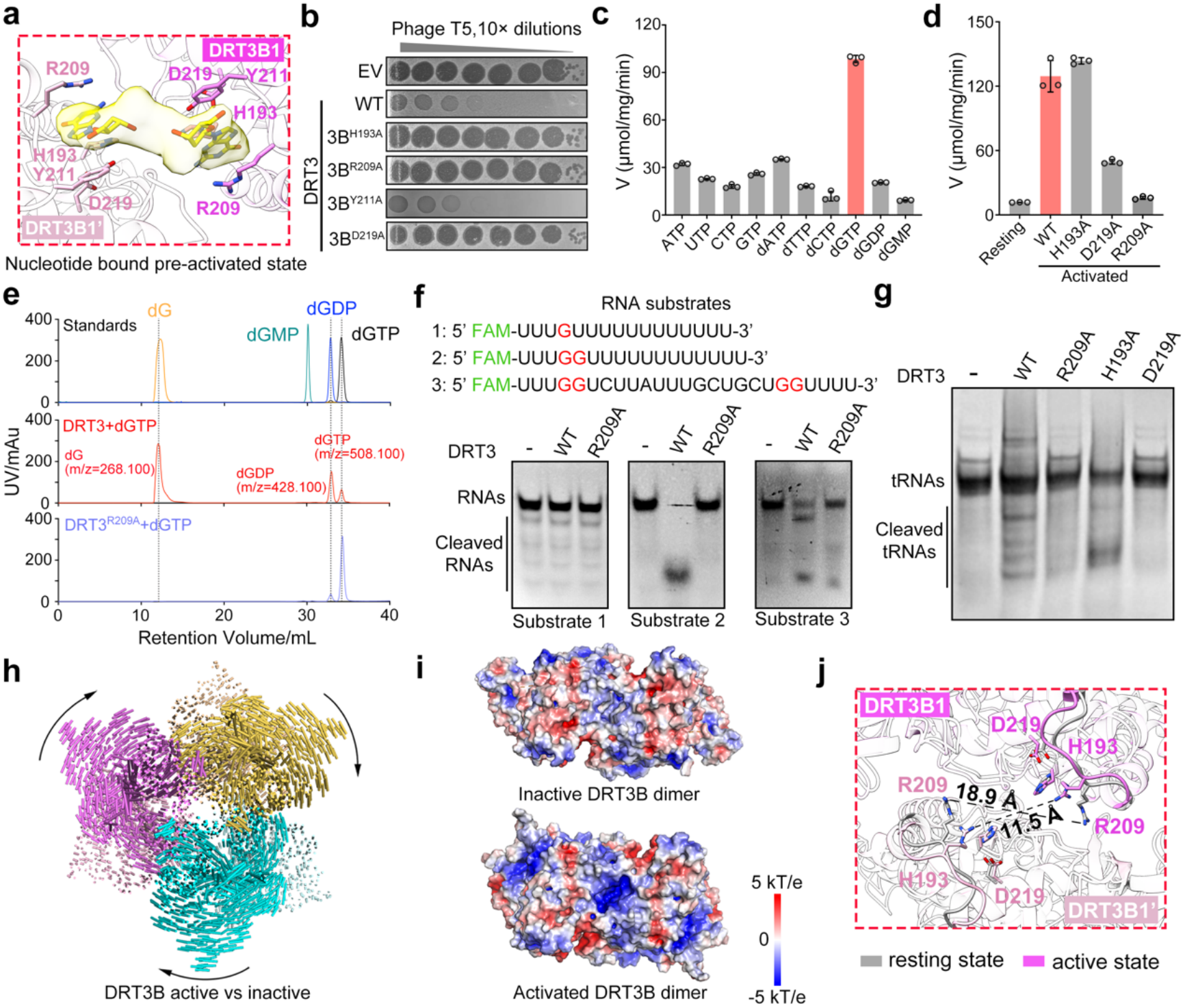
Duplex DNA activates DRT3 to hydrolyze dGTP and cleave GG-prefering RNA. **a**, Close-up view of the nucleotide-binding pocket of DRT3B in the Bas63-088-treated, nucleotide-bound pre-activated complex. Because the density was insufficient to unambiguously identify the bound nucleotide, dG was modeled to represent the resolved guanine-containing moiety. **b**, Effects of the indicated mutations on DRT3-mediated antiphage activity. Images are representative of three independent biological experiments. **c**, Malachite green assays measuring hydrolysis of the indicated nucleotides by the purified duplex DNA-activated DRT3 complex following incubation with dNTPs. Reaction rates (V) were measured at dGTP concentration of 500 µM. **d**, Mutation of key residues in the dGTPase active site at the DRT3B interprotomer interface impairs dGTPase activity. **e**, Activated DRT3 cleaves dGTP to generate dG or dGDP, whereas the R209A mutant exhibits no dGTPase activity. **f**, Cleavage of different RNA substrates by activated DRT3 or R209A mutant. **g**, Analysis of *in vitro* cleavage of tRNAs by DRT3 or its mutants. **h**, Rotation of the lower DRT3B trimer relative to the upper trimer upon activation. **i**, Electrostatic surface representation of DRT3B in the resting and duplex DNA-activated states. **j**, Structural comparison of the resting and duplex DNA-activated states showing reconstruction of the composite dGTP-binding site and convergence of the two R209 residues. For fig. f and g, images are representative of two independent experiments with similar results. Data in c and d are mean ± s.d. from three independent biological replicates.

### Activated DRT3 also functions as a GG-preferring RNA endonuclease

Given that the DRT3 nucleotide-binding pocket can accommodate two guanine bases and that activated DRT4 was recently reported to exhibit G-specific RNA cleavage^12^, we asked whether activated DRT3 also possesses nucleic acid cleavage activity. We first tested ssDNA substrates containing GG sequences but detected no cleavage (Extended Data Fig. 8h). In contrast, activated DRT3 efficiently cleaved RNA, preferentially at GG sites, whereas neither the resting complex nor the R209A mutant showed detectable activity (Fig. 5f and Extended Data Fig. 8i), indicating that RNase activity is activated by duplex DNA formation and depends on the same catalytic pocket responsible for dGTP hydrolysis at the DRT3B interprotomer interface. Given the presence of accessible GG sequences in tRNA anticodon loops, we next examined whether tRNAs serve as its substrates. The results showed that activated DRT3 efficiently cleaved tRNAs, whereas alanine substitution of R209 or D219 abolished this activity (Fig. 5g), demonstrating that tRNA cleavage occurs through the nucleotide-binding pocket at the DRT3B interprotomer interface. To map the cleavage sites, we performed small RNA sequencing of DRT3-cleaved tRNAs. Compared with the R209A mutant, activated wild-type DRT3 generated enriched 5′ ends predominantly around the anticodon regions. Sequence analysis revealed that cleavage occurred preferentially at GG dinucleotides, with a smaller fraction at GA or GC sites (Extended Data Fig. 8j). Together, These results establish activated DRT3 as a GG-preferring RNA endonuclease that shares an overlapping catalytic pocket with dGTPase activity at the DRT3B interprotomer interface, demonstrating that duplex DNA reprograms DRT3B into a dual-function dGTPase–RNase.

### Mechanism of duplex DNA-actived duel dGTPase and RNase acivities

To understand how duplex DNA activates dGTP hydrolysis and RNA clevage, we compared the resting and duplex DNA-activated structures of DRT3. Duplex DNA formation induces rotation of the lower trimer relative to the upper trimer, rearranging the hexamer and generating a positively charged nucleotide-binding pocket at the interface between opposing DRT3B protomers (Fig. 5h, i). This rearrangement brings the conserved R209 residues of adjacent DRT3B subunits closer together, reducing the distance between their side chains from 18.9 to approximately 11.5 Å (Fig. 5j), thereby reconstituting a composite catalytic pocket for dGTP hydrolysis or RNA cleavage. Notably, the nucleotide-bound pre-activated state contains an incompletely formed DNA duplex and retains a more open nucleotide-binding pocket, with an R209–R209 distance of 13.7 Å (Extended Data Fig. 8k). These structures suggest that progressive pocket closure accompanies DRT3 activation.

Structural comparisons further reveal how duplex DNA formation relieves DRT3 autoinhibition. In the resting state, the nascent poly(AC) product occupies the DRT3B catalytic pocket, whereas the 5′ end of poly(GT) remains restrained within the DRT3A catalytic pocket (Fig. 2e–g). Following phage recognition, Bas63-088 remodels the DRT3 complex, potentially facilitating the release of poly(GT) and its annealing with the complementary poly(AC) strand. Duplex formation extracts poly(AC) from the DRT3B catalytic pocket, which is subsequently occupied by dCTP, stabilizing the active conformation (Fig. 3b, e, f). This mechanism is reminiscent of DRT4, in which release of newly synthesized ssDNA activates a downstream RNase effector^12^. Unlike DRT4, however, DRT3 uses duplex DNA as an allosteric switch to remove the autoinhibitory poly(AC) strand from DRT3B and reprogram it from a reverse transcriptase into a duel function dGTPase-RNAase, with a shared catalytic pocket formed at the interface between adjacent DRT3B protomers. These findings reveal an unexpected mechanism by which DNA synthesis switches an antiviral reverse transcriptase into a a duel function dGTPase-RNAase.

### DRT3 cleaves GG-preferring RNA and depletes intracellular dGTP *in vivo*

To investigate RNA cleavage and dGTP depletion by DRT3 *in vivo*, we first performed small RNA sequencing (17–200 nt) of cells expressing wild-type DRT3 or the R209A mutant in the presence of Bas63-088. Wild-type DRT3 increased tRNA-derived reads, which mapped predominantly to the anticodon loops, with 5′-end analysis revealing enrichment of consecutive guanines near cleavage sites (Fig. 6a, b and Extended Data Fig. 9a). As this analysis was restricted to 17–200 nt fragments, cleavage of other RNA species may be underestimated. Given the association between tRNA cleavage, translation inhibition and chromosome compaction^29–31^, we examined chromosome organization and found pronounced compaction upon DRT3 activation, which was abolished by R209A (Fig. 6c). These results together indicates GG-preferring RNA cleavage by DRT3 *in vivo*. We next examined whether DRT3 also depletes intracellular dGTP, given its dGTPase activity *in vitro* (Fig. 5d) and the role of bacterial dGTPases in antiphage defense^32, 33^. Co-expression of DRT3 and Bas63-088 substantially reduced intracellular dGTP levels, whereas the other three dNTPs remained largely unchanged (Fig. 6d and Extended Data Fig. 9b). Importantly, this reduction was abolished by the R209A mutation, linking intracellular dGTP depletion to the DRT3B nucleotide-binding pocket (Extended Data Fig. 9c, d). Time-course analysis showed that dGTP levels decreased approximately twofold after 1 h, without substantial loss of viability, and three- to fourfold after 2 h, coinciding with pronounced cell death (Extended Data Fig. 9c, d), suggesting that dGTP depletion contributes to DRT3-mediated cell death. We next examined intracellular nucleotide levels following phage infection. DRT3-expressing cells showed a pronounced reduction in dGTP and a modest decrease in dATP, whereas dCTP and dTTP accumulated (Fig. 6e and Extended Data Fig. 9e). Importantly, infection reduced intracellular dGTP in cells expressing wild-type DRT3 but not the R209A mutant , which disrupts the nucleotide-binding pocket at the DRT3B interprotomer interface (Fig. 6f). These results establish that DRT3-mediated dGTP depletion depends on the R209-containing nucleotide-binding pocket at the DRT3B interface rather than the reverse transcriptase active sites. Together, our findings demonstrate that activated DRT3 exhibits both RNA-cleaving and dGTP-depleting activities *in vivo*, which jointly contribute to abortive infection and antiphage defense.

**Fig. 6.**
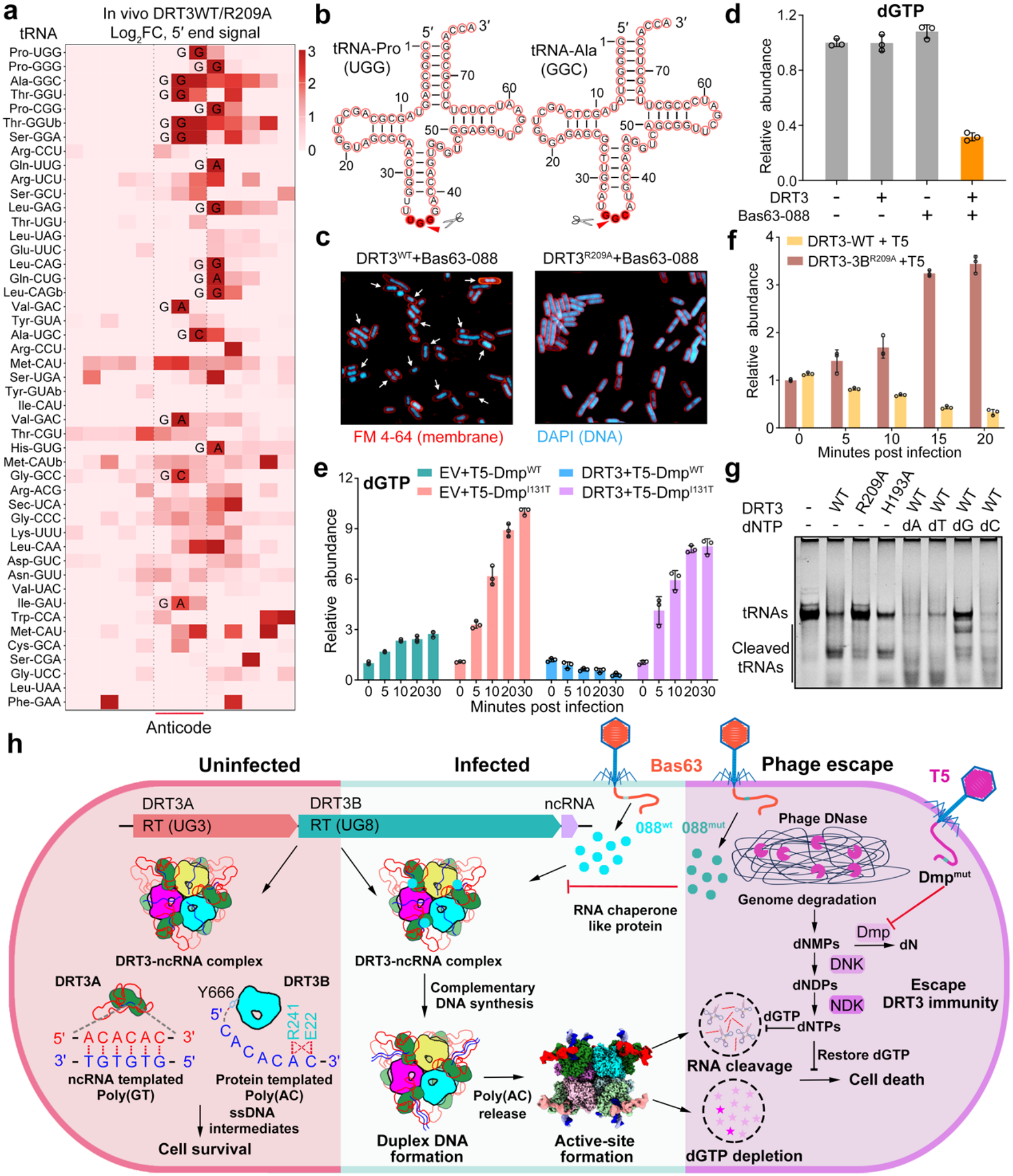
DRT3 cleaves GG-prefering RNA and depletes intracellular dGTP to mediate antiphage defense. **a**, Heatmaps show the 5′-end signals for individual annotated *E. coli* tRNAs from *in vivo* RNA sequencing. Sequences include the anticodon and five flanking nucleotides on each side. Colours represent the mean log₂ fold change in 5′-end CPM between cells expressing wild-type DRT3 and the R209A mutant in the presence of Bas63-088. **b**, Schematic representations of the secondary structures of tRNA Pro(UGG) and Ala(GGC), with DRT3 cleavage sites indicated. **c**, Fluorescence microscopy images of cells expressing wild-type (WT) or RNase-inactive (R209A) DRT3 in the presence of Bas63-088. Cell membranes were stained with FM 4-64 (red), and DNA was stained with DAPI (blue). Arrows indicate cells showing DNA compaction away from the cell membrane. Images are representative of three independent biological replicates. **d**, Intracellular dGTP levels in *E. coli* expressing DRT3, Bas63-088 or both. Cells were grown to mid-log phase in LB medium, induced with arabinose for 4 h, and intracellular dGTP was quantified by LC–MS/MS. **e**, Intracellular dGTP concentrations in *E. coli* following infection with wild-type T5 phage or the *dmp* escape mutant. **f**, Intracellular concentrations of dGTP in *E. coli* expressing WT DRT3 or the R209A mutant following infection with wild-type T5 phage. **g**, *In vitro* tRNA cleavage by DRT3 and the indicated mutants in the absence or presence of the indicated nucleotides (2 mM). **h**, Proposed model for DRT3-mediated antiphage immunity. In the absence of phage infection, DRT3 remains autoinhibited, with poly(GT) and protein-primed poly(AC) intermediates retained in their respective catalytic pockets. Upon infection, Bas63-088 remodels DRT3, facilitating complementary poly(GT)–poly(AC) duplex formation. Duplex formation releases poly(AC) from the DRT3B catalytic pocket, enabling assembly of the composite dGTPase/RNase active site at the DRT3B interprotomer interface. Activated DRT3 hydrolyzes dGTP and cleaves GG-prefering RNA, triggering abortive infection. Phages escape through mutations in Bas63-088 that prevent DRT3 activation or in Dmp that elevate intracellular dGTP levels, thereby counteracting dGTP depletion and inhibiting RNase activity. Data in d–f are shown as individual data points with mean ± s.d. from three independent biological replicates. For fig. c and g, data are representative of two independent experiments.

### Phages escape DRT3 immunity by elevating intracellular dGTP levels

Our phage escape analysis independently implicated nucleotide metabolism in DRT3 immunity (Fig. 4b, d). Although wild-type Dmp does not activate DRT3 (Extended Data Fig. 5a), its expression in host cells restored DRT3-mediated resistance against the corresponding escape phage (Fig. 4d), identifying Dmp as a determinant of phage escape. In T5, Dmp is a pre-early deoxynucleoside-5′-monophosphatase that converts host DNA degradation products (5′-dNMPs) into excretable deoxynucleosides^34, 35^. Accordingly, dmp mutants retain host DNA degradation products, leading to the reincorporation of approximately 30% of host DNA thymine into phage DNA^34, 35^. Previous studies showed that Dmp mutant phages elevate intracellular dNTP pools during infection^36^, suggesting that they may counteract DRT3-mediated dGTP depletion. Consistent with this model, whereas wild-type T5 infection markedly depleted intracellular dGTP in DRT3-expressing cells, infection with the Dmp I131T escape mutant increased intracellular dGTP levels by approximately tenfold (Fig. 6e), potentially counteracting DRT3-mediated dGTP depletion. We next asked whether elevated dGTP could also inhibit DRT3-mediated RNA cleavage. Given that dGTPase and RNase activities share an overlapping catalytic pocket, we reasoned that excess dGTP might competitively inhibit RNA cleavage. Indeed, high dGTP concentrations markedly inhibited DRT3-mediated cleavage of tRNA and linear RNA *in vitro*, whereas other dNTPs had little effect (Fig. 6g and Extended Data Fig. 9f). Conversely, tRNA partially inhibited dGTP hydrolysis (Extended Data Fig. 9g), further supporting competition between the two substrates for the shared catalytic pocket. Thus, Dmp I131T may promote phage escape by elevating intracellular dGTP to counteract both DRT3-mediated dGTP depletion and RNA cleavage. Together, these findings reveal two distinct routes of phage escape: mutations in the phage trigger Bas63-088 prevent DRT3 activation, whereas mutations in the nucleotide metabolic enzyme Dmp elevate intracellular dGTP levels to counteract both dGTP depletion and RNA cleavage by activated DRT3.

## Discussion

In this study, we uncover an unexpected reverse transcriptase-mediated antiphage defense mechanism in which newly synthesized complementary duplex DNA functions as an allosteric switch that reprograms a reverse transcriptase into into an enzyme with two distinct activities: dGTP hydrolysis and RNA cleavage, thereby directly coupling reverse transcription to antiviral nucleotide depletion and RNA cleavage. Based on our structural, biochemical and genetic analyses, we propose a mechanistic model for DRT3-mediated immunity (Fig. 6h). In the absence of phage infection, DRT3 adopts an autoinhibited resting state in which DRT3A contains a primed poly(GT) intermediate, whereas the catalytic pocket of DRT3B is occupied by a protein-primed poly(AC) product that prevents formation of the composite dGTPase-RNase active site. Upon phage infection, the RNA chaperone-like protein Bas63-088 remodels the DRT3 complex, allowing duplex DNA formation between the complementary poly(GT) and poly(AC) strands. Duplex DNA formation extracts the poly(AC) strand from the DRT3B catalytic pocket, driving the reconstruction of a composite active site capable of both dGTP hydrolysis and GG-preferred RNA cleavage. The activated DRT3 selectively hydrolyzes intracellular dGTP and cleaves GG-prefering RNA substrates, thereby triggering abortive infection. Phages evade this pathway through two distinct strategies: mutations in Bas63-088 prevent DRT3 activation, whereas mutations in the nucleotide metabolic enzyme Dmp restore intracellular dGTP levels, counteracting DRT3-mediated nucleotide depletion and inhibiting RNA cleavage.

Although reverse transcription is a conserved feature of DRT systems, both the mechanisms of DNA synthesis and the functions of the resulting DNA products differ substantially among DRT families^6–15, 21, 22, 37, 38^. With the exception of DRT3, the well-defined DRT systems (DRT1-11) encode a single reverse transcriptase^1, 2, 15, 39^. However, the functions of DNA products remain unknown for most DRT systems. Our previous work, together with studies from other groups, showed that DRT2-generated DNA reconstructs the promoter of the membrane-targeting toxin gene *neo*^6–9^. In our another study, we show that poly(A) DNA synthesized by DRT9 sequesters phage SSB proteins^10^. During the preparation of our manuscript, two independent groups reported that DRT3 combines ncRNA-templated reverse transcription with protein-templated DNA synthesis to generate complementary DNA strands that form a duplex^24, 25^. However, the mechanism by which this duplex DNA contributes to antiphage defense remained unknown. Here, we show that rather than functioning directly as an antiviral molecule, the duplex DNA acts as an allosteric switch that converts DRT3B into a duel function dGTPase and RNase, leading to intracellular dGTP depletion and RNA cleavage. Notably, DRT3 uses the same nucleotide-binding pocket at the DRT3B interprotomer interface for both dGTP hydrolysis and RNA cleavage, with reciprocal inhibition indicating competition between the two substrates. Thus, DRT3 can target both nucleotide availability and RNA integrity, potentially disrupting DNA and protein synthesis to restrict phage propagation. Together, these findings further expand the mechanistic diversity by which DRT systems couple reverse transcription to antiviral defense.

Activation of dGTP hydrolysis places DRT3 within a broader class of defense systems that restrict viral replication by depleting intracellular nucleotide pools. This strategy is evolutionarily conserved from human SAMHD1^40^ to bacterial dGTPases^32^ and the recently described Clover defense system^41^. Unlike these systems, however, DRT3 couples reverse transcription directly to dGTP hydrolysis through duplex DNA-mediated allosteric activation. Dmp mutations reveal an additional phage escape strategy in which elevated intracellular dGTP counteracts both DRT3-mediated nucleotide depletion and RNA cleavage. Together, these findings identify reverse transcriptase-mediated metabolic reprogramming as an additional strategy of bacterial antiviral defense and highlight nucleotide metabolism as a target of phage counter-defense. In summary, our work reveals an unexpected reverse transcriptase-mediated defense mechanism in which the complementary duplex DNA generated by reverse transcription acts as a molecular switch to reprogram the reverse transcriptase into a duel-function dGTPase-RNase. These findings broaden our understanding of the functional versatility of bacterial reverse transcriptases beyond DNA synthesis.

## Materials and methods

### Bacterial strains and bacteriophages

*E. coli* strains DH5α, BL21 Star (DE3) and MG1655 were used for plasmid reconstruction, protein expression, and phage defense experiments, respectively. Phages T4, T5 and T7 were provided by Xiao Yi’s lab at Shenzhen Institutes of Advanced Technology, Chinese Academy of Science. Phages T1 (11303-B1), T2 (11303-B2) and T6 (11303-B6) were obtained from the American Type Culture Collection (ATCC). Phage lambda (DSM 4499) and Basel collection phages were obtained from Leibniz Institute DSMZ-German Collection of Microorganisms and Cell Cultures GmbH.

### Plasmid cloning, protein expression and purification

The *Escherichia coli* DRT3 composed of DRT3A fused with a C-terminal strep tag and DRT3B fused with N-terminal 6×His tag as well as their downstream ∼500 bp sequences, were synthesized by GENEWIZ and cloned into the pRSFDuet-1 plasmid. The synthesized pRSFDuet-1-DRT3-HIS-Strep plasmid was transformed into *Escherichia coli* BL21 Star (DE3) and cultured at 37 °C with shaking at 220 r.p.m. Protein expression was induced by adding 1 mM isopropyl-β-D-thiogalactoside (IPTG, Sangon) when the OD_600_ reached 0.6∼0.8. After 20 hours of incubation at 18 °C, cells were harvested, resuspended in lysis buffer (20 mM Tris-HCl pH 8.0, 150 mM NaCl), and lysed by sonication (3s on, 3s off, 40 minutes total). The lysate was centrifuged at 32,914 g for 30 minutes, and the supernatant was loaded onto a Strep-tag II column (Smart Lifesciences). The column was washed three times with lysis buffer, and proteins were eluted with buffer A (20 mM Tris-HCl pH 8.0, 150 mM NaCl) supplemented with 20 mM D-biotin, followed by loading onto a 5 mL Heparin column (Cytiva). Elution was performed using a linear gradient from 150 mM to 1 M NaCl in 20× column volumes. Further purification was carried out on a Superdex 200 Increase 10/300 GL column (Cytiva) with buffer containing 20 mM Tris-HCl pH 8.0, 150 mM NaCl. Mutants were generated by site-directed mutagenesis and purified following the same protocol.

### Purification of Bas63-088 protein

The Bas63-088 coding sequence with a C-terminal 6×His tag was amplified by PCR from the phage genome and cloned into the pETDuet plasmid. The plasmid was transformed into *E. coli* BL21 Star (DE3) and cultured at 37 °C with shaking at 220 r.p.m. Protein expression was induced by adding 1 mM isopropyl-β-D-thiogalactoside (IPTG, Sangon) when the OD₆₀₀ reached 0.6–0.8. After incubation at 18 °C for 20 h, cells were harvested, resuspended in lysis buffer (20 mM Tris-HCl pH 8.0, 300 mM NaCl, 20 mM imidazole), and lysed by sonication (3 s on, 3 s off, 40 min total). The lysate was centrifuged at 32,914 g for 30 min, and the supernatant was loaded onto Ni-NTA resin (Smart Lifesciences). The column was washed three times with lysis buffer, and proteins were eluted with Ni elution buffer (20 mM Tris-HCl pH 8.0, 300 mM NaCl, 300 mM imidazole). The eluate was concentrated by repeated ultrafiltration using Amicon Ultra Centrifugal Filters (Millipore Sigma) at 5,000 g for 15 min at 4 °C, simultaneously reducing the sample volume and exchanging the buffer to buffer A (20 mM Tris-HCl pH 8.0, 150 mM NaCl), followed by loading onto a 5 mL Heparin column (Cytiva). Elution was performed using a linear gradient from 150 mM to 1 M NaCl in 20 column volumes. Further purification was carried out on a Superdex 200 Increase 10/300 GL column (Cytiva) in buffer containing 20 mM Tris-HCl pH 8.0, 150 mM NaCl. Mutants were generated by site-directed mutagenesis and purified following the same protocol.

### Cryo-EM sample preparation and data acquisition

Aliquots (3.5 μL) of purified DRT3 (∼3000 ng/μL RNA) or DRT3–dNTPs complex samples (∼3000 ng/μL RNA; incubated with 1 mM dNTPs and 5 mM MgCl₂ at 37 °C for 5 min) were applied onto glow-discharged UltrAuFoil 300-mesh R1.2/1.3 grids (Quantifoil). For the DRT3–dNTPs–088 sample, the DRT3 complex was incubated with dNTPs and MgCl₂ for 5 min and then with Bas63-088 for an additional 5 min before application onto the glow-discharged grids. The grids were then blotted for 2.5 s and plunge-frozen in liquid ethane vitrified by liquid nitrogen using Vitrobot Mark IV (FEI Company) at 8 ℃ and 100% humidity. For data acquisition, the grids were transferred to FEI Titan Krios electron microscope operating at 300 kV, and movies (32 frames, total accumulated dose 50 e-/Å2) were collected using a direct electron detector Gatan K3 in the super-resolution mode with a defocus range from -1.5 to -2.5 μm. Automated single-particle data acquisition was performed with the EPU (Thermo Fisher Scientific) program at a nominal magnification of 105,000, yielding a final pixel size of 0.827 Å.

### Cryo-EM data processing

Micrographs processing was performed by RELION 3.1^42^ and cryoSPARC v4.7.1^43^. Images were first imported into RELION 3.1 and motion correction was performed with MotionCor2^44^. Contrast transfer function (CTF) parameters were then estimated by CTFFind4^45^. Particles were auto picked using the Laplacian-of-Gaussian method, and these extracted particles were subject to several rounds of 2D classification using cryoSPARC v4.7.1^43^. A total of 63,158, 168,069 and 107,989 particles were used for Ab-Initio reconstruction for DRT3-resting complex, DRT3 elongation intermediate/duplex DNA-activated complex and DRT3 nucleotide-bound pre-activated complex. After several iterations of heterogeneous refinement, particles corresponding to the complex underwent CTF refinement followed by another round of NU-Refine and subjected to DeepEMhancer^46^ or EMReady2^47^ to reduce noise levels and obtain more detailed experimental maps. All cryo-EM reconstructions were validated with the gold standard Fourier shell correlation using the 0.143 threshold. Local resolution estimates were calculated from two half data maps in cryoSPARC v4.7.1^43^. Details related to data processing were shown in Extended Data table 1.

### Phage plaque assays

*E. coli* MG1655 carrying pACYC184 (an empty vector control), pACYC184-DRT3, or its mutant variants, were grown to saturation in LB containing 10 mg/L tetracycline at 37 ℃. 200 μL of bacterial culture was mixed with 20 mL melted MMB 0.5% agar (LB, 5 mM MgCl_2_, 5 mM CaCl_2_, 0.1 mM MnCl_2_, 0.5% agar) containing 10 mg/L tetracycline, then poured into square plates. Ten-fold serial dilutions in phosphate buffered saline (PBS) were prepared for each phage. For T2, T4, T5, T6, λ and Basel collection phages, 10 μL drops were spotted onto the dried top bacterial layer, while for T1 and T7 phages, 5 μL drops were used. Plaque-forming units (PFUs) were determined by counting the plaques after overnight incubation at 37 ℃. Phage defense activity was assessed by calculating the fold reduction in efficiency of plating (EOP), determined by dividing the plaque-forming units per mL (PFU mL^-1^) on a lawn of empty vector control cells by the PFU mL on a lawn of defense system-expressing cells.

### Phage-infection dynamics in liquid medium

Plasmid pACYC184-DRT3 or a negative control (empty vector) were transformed into *E. coli* MG1655, respectively. Individual colonies were inoculated in liquid LB with tetracycline (10 mg L^−1^) and grown overnight at 37 ℃ with shaking at 200 r.p.m. The next day, the bacterial suspensions were diluted 1:100 in LB medium containing 10 mg L^-1^ tetracycline and grown at 37 ℃ to OD_600_ of 1. The bacterial culture was then diluted 1:5 in LB medium containing 10 mg L^-1^ tetracycline, and 180 μL of the culture were transferred into wells in a 96-well plate. Phage lysates (20 μL) were added to each well, achieving final multiplicities of infection (MOI) of 5, 0.5, 0.05, with 20 μL PBS buffer used for uninfected control. MOI was calculated as the ratio of phage PFU to bacterial CFUs, assuming 8 × 10^8^ CFU/mL at OD_600_ of 1.0. Optical density measurements at 600 nm were taken every 2 min using an Agilent BioTek Synergy H1 at 37 ℃. Data analysis was performed using GraphPad Prism 9.

### Isolation of escaped phage mutants

To isolate the phage mutants that escape DRT3 defense, ten-fold serial dilutions of phages (Bas63 and T5) were plated on bacteria expressing DRT3 defense system. Plates were incubated overnight at 37 ℃, and single plaques were picked into 3 mL liquid culture of bacteria expressing the DRT3 defense system. These escape phages were incubated with DRT3 expressing cells overnight at 37 ℃ with shaking at 200 r.p.m, and then centrifuged at 16000 g for 5 min to collect the supernatants. To test the phages for the ability to escape DRT3 defense, a small drop plaque assay was used as described above. Phages able to escape DRT3 defense were subject to two consecutive rounds of single plaque picking and purification to confirming their escape ability.

### Extraction and sequencing of phage genome

Phage genomes were extracted from 1 mL of each amplified mutant phages and wild-type (WT) phages, using a phage DNA isolation kit (Norgen BIOTEK). DNase I (1 μg mL^-1^, TIANGEN) and RNase A (1 μg mL^-1^, TIANGEN) were added to hydrolyse host nucleic acids for 30 minutes at 37 ℃, followed by DNase I inactivation at 75 ℃ for 5 minutes. Proteinase K (5 μL, 20 mg/mL) was added and incubated at 55 ℃ for 30 minutes. Lysis buffer B (1mL, Provided by the kit) was added, vortexed and incubated at 65 ℃ for 30 minutes. Isopropanol (320 μL) was added to the lysate, vortexed briefly, and loaded onto the column. After centrifugation (1 minute at 6000 g), the column was washed three times with 400 μL wash buffer, and the phage genome DNA was eluted with 30 μL double distilled water.

Genomic re-sequencing and mutation analysis were conducted by GENEWIZ, Inc. (Suzhou, China) on an Illumina NovaSeq6000 sequencer. Library preparations were constructed following the manufacturer’s protocol. Genomic DNA (200 μg per sample) was fragmented to an average size of 300-350 bp by Covaris. The fragments were processed for end repair, 5’ phosphorylation, and 3’ adenylation and adapter ligation. After size selection with DNA cleanup beads. Samples were amplified by PCR for 8 circles with P5 and P7 primers, with both primers carrying sequences which can anneal with flow cell to perform bridge PCR and P7 primer carrying a six-base index allowing for multiplexing. Libraries were validated using an Agilent 2100 bioanalyzer and sequenced paired-end PE150 on the Illumina NovaSeq6000 System. Reads were aligned to the phage reference genomes (GenBank accession numbers: MZ501086.1 (Bas63 phage), AY587007.1 (T5 phage)).

### Extraction and sequencing of DRT3 ncRNA

DRT3 RNA was extracted from purified DRT3 protein using TRIzol (Beyotime) and purified with a Direct-zol RNA MiniPrep Plus kit (Zymo). Briefly, mixed purified DRT3 protein with 1mL TRIzol regent (Beyotime) and vortexed for 15 s and incubated at room temperature for 5 min, then added 2 ml ethanol. The solution was loaded on Zymo-Spin IIICG Column and centrifuge, after DNase I treatment, the RNA was washed by Direct-zol RNA Prewash and RNA wash buffer, and eluted by adding 100 μl of DNase/RNase-Free Water. RNA was qualified using NanoDrop (Thermo Fisher Scientific Inc.) and running in 1% agarose gel in 1× tris-acetate-EDTA buffer. Purified RNA was sequencing on an Illumina NovaSeq6000 sequencer conducted at GENEWIZ, Inc. (Suzhou, China).

### Southern blot analysis

cDNA synthesized *in vitro* was used for Southern blot analysis. Equal volumes (15 μl) of DNA were loaded onto a 1% agarose gel and run at 120 V. After electrophoresis, cDNA was transferred to a positively charged nylon membrane for 60 min at 260 mA in 0.5× TBE transfer buffer (G-CLONE). The cDNA was cross-linked to the membrane using a UV light crosslinker. The membrane was then pre-hybridized in BeyoHybrid Hybridization Buffer (Beyotime) for 2 hours at 42°C. 5’-biotinylated oligonucleotide probe specific to the target sequence was added to the hybridization buffer at a final concentration of 10 pmol/ml, and hybridization was carried out overnight at 42°C.

Following hybridization, the membrane was washed twice with Low Stringency Wash Solution (Beyotime) for 5 min each at 42°C, and then washed use High Stringency Wash Solution (Beyotime) for 15 min at 42°C. After that, washed the membrane once with 1× Washing Buffer (Beyotime) and blocked in Blocking Buffer (Beyotime) for 15 min at room temperature. The blocking buffer was supplemented with Streptavidin-HRP Conjugate (1:2000 dilution) for membrane incubation at room temperature for 15 min. After incubation, the membrane was washed quickly in 1× Washing Buffer (Beyotime) for 1 min, followed by four additional washes with 1× Washing Buffer (Beyotime). The membrane was then transferred to a new container containing Equilibration Buffer (Beyotime) and incubated at room temperature for 5 min. The membrane was developed using BeyoECL Moon Working Solution (Beyotime) and imaged using the ChempGel 7000 Molecular Imager (SageCreation, Beijing, China).

### *In vivo* growth toxicity assays

Wild-type or mutant variants of plasmids pACYC184-DRT3 and pBAD-088, pBAD-DMP were co-transformed into E. coli Mg1655 competent cells. Transformed colonies were cultured overnight at 37 °C in LB medium supplemented with 2 % glucose and dual antibiotics (10 μg/mL Tetracycline and 100 μg/mL ampicillin). A fresh LB-glucose medium containing identical antibiotics was inoculated with 1% (v/v) of the overnight culture and incubated at 37 °C with shaking until mid-log phase growth (OD600= 0.6). Cells were harvested by centrifugation (4,500 rpm, 2 min) and subjected to two sequential washes using antibiotic-free, glucose-free LB medium, with each wash step performed under identical centrifugation conditions (4,500 rpm, 2 min). The washed cell pellets were resuspended in LB medium containing 2% glucose (m/v) to suppress protein expression or 0.2% L-arabinose (m/v) and incubated at 37 °C (250 rpm) for 4 hours. Then serially diluted through ten-fold increments using antibiotic-free, glucose-free LB medium. 10 µL aliquots were then taken from each dilution and pipetted onto LB agar plates supplemented with the additives (2% glucose to suppress protein expression or 0.2% L-arabinose to induce protein expression) and the same antibiotics as mentioned. The plates were subsequently incubated at 37 °C overnight.

### *In vitro* cDNA synthesis assays

Reactions were carried out by adding 40 ng/μL of the DRT3-ncRNA complex and the indicated concentrations of deoxynucleotides into a reaction buffer containing 20 mM Tris-HCl (pH 8.0), 150 mM NaCl, and 5 mM MgCl_2_. The final reaction volume was 100 μL, and reactions were incubated at 37 °C for 180 minutes unless otherwise specified. To remove the bound ncRNA, 20 μg/mL RNase A (TIANGEN) was added and incubated for 30 minutes at 37 °C. Then, 4 mg/mL proteinase K (TIANGEN) was added, and the solution was incubated at 65 °C for 30 minutes. To extract the cDNA, the protease-treated solution was heated to 95 °C for 10 minutes to inactivate proteinase K. The cDNA was precipitated by adding an equal volume of pre-cooled isopropanol and incubating for 1 hour at -80 °C, followed by centrifugation at 21,130 g for 15 minutes. The supernatant was discarded, and the pellet was washed once with 75% ethanol solution and allowed to dry. The final cDNA samples were dissolved in 50 μL of ddH_2_O. If needed, the cDNA products were digested with ssDNase (NEB, M0502) or dsDNase (Beyotime, D7028S). Then, the cDNA products were analyzed by running 1% agarose gels in 1× tris-acetate-EDTA buffer, followed by staining with GelRed (Tsingke Biotechnology Co., Ltd.) and visualizing with a ChempGel 7000 molecular imager (SageCreation Beijing, China)

### Cell lysate preparation

*E. coli* MG1655 cultures were grown overnight, diluted 1:100 in LB medium, and cultured at 37 °C with shaking at 200 rpm until the OD_600_ reached 1. The cultures were then infected with either wild-type T5 phage or *dmp* mutant phage at a final MOI of 5. At 0, 5, 10, 20 and 30 minutes post-infection, 3 mL samples were collected, centrifuged for 5 minutes at 15,000 g, and washed three times with PBS buffer. The pellets were resuspended in 1 mL of 80% methanol (pre-chilled to −80 °C) and lysed by sonication (3 s on, 3 s off, 15 minutes) using an Avestin EmulsiFlex-C3 homogenizer. The lysate was incubated overnight at −80 °C. The lysate was then centrifuged at 14,000 g for 20 minutes at 4 °C, and the metabolite-containing supernatant was transferred to a new tube on ice. The supernatant was dried to a pellet using a SpeedVac vacuum concentrator (Thermo Fisher) without heat. The dried samples were stored at −80 °C until LC-MS analysis.

For DRT3 and 088 co-transformed samples, fresh LB-glucose medium containing identical antibiotics incubated at 37 °C with shaking until mid-log phase growth (OD600= 0.3). Then add 0.2% L-arabinose (m/v) and induced at 37 °C for 4 hours. Cells were harvested by centrifugation (4,000 rpm, 15min) and subjected to two sequential washes using 1x PBS, with each wash step performed under identical centrifugation conditions (4,000 rpm, 15 min). The pellets were resuspended in 1 mL of 80% methanol (pre-chilled to −80 °C) and lysed by sonication (3 s on, 3 s off, 15 minutes) using an Avestin EmulsiFlex-C3 homogenizer. The lysate was incubated overnight at −80 °C. The lysate was then centrifuged at 14,000 g for 20 minutes at 4 °C, and the metabolite-containing supernatant was transferred to a new tube on ice. The supernatant was dried to a pellet using a SpeedVac vacuum concentrator (Thermo Fisher) without heat. The dried samples were stored at −80 °C until LC-MS analysis.

### Quantification of nucleotides by UPLC-MS

Nucleotide quantification was performed using a Dionex Ultimate 3000 UPLC system coupled to a TSQ Quantiva Ultra triple-quadrupole mass spectrometer (Thermo Fisher Scientific, CA). Reverse-phase chromatography was carried out on a C18 column with a mobile phase composed of 10 mM tributylamine, 15 mM acetate in water (A), and 100% methanol (B). A 25-minute gradient was used, starting from 5% to 90% mobile phase B. Data were acquired in selected reaction monitoring (SRM) mode for dNTPs, with both Q1 and Q3 resolution set at 0.7 FWHM. Source voltage was 3500 V for positive and 2500 V for negative ion modes. Source parameters included a spray voltage of 3000 V, capillary temperature of 320 °C, heater temperature of 300 °C, sheath gas flow rate of 35, and auxiliary gas flow rate of 10. Data analysis and quantification were conducted using Xcalibur 4.5.445.18 (Thermo Fisher Scientific).

### Pull down assay

Purified Strep-tagged DRT3-ncRNA complexes were incubated with His-tagged Bas63-088 at 4 °C for 3 hours in the absence or presence of 100 μM dNTPs in a binding buffer (20 mM Tris–HCl, pH 8.0, 150 mM NaCl, 5mM MgCl₂). The complex was loaded onto a Strep-tag II column (Smart Lifesciences), washed three times with binding buffer, and proteins were eluted with binding buffer containing 20 mM D-biotin. Eluted proteins were analyzed by 4-20% SDS-PAGE.

### dGTPase activity assay

Purified DRT3 protein was pre-incubated with dNTPs at 37 °C for 10 min in a reaction buffer containing 20 mM Tris-HCl (pH 8.0) and 5 mM MgCl₂. Following incubation, the protein was captured using Strep-tag II column (Smart Lifesciences), extensively washed to remove unbound nucleotides, and subsequently eluted. The recovered protein was then used for the dGTPase activity assay. DRT3 protein incubated under identical conditions in the absence of dNTPs was used as a negative control. To determine the *in vitro* enzymatic activity, a reaction mixture with a total volume of 50 μL was prepared, containing 0.5 mM nucleotide substrate, 100 mM NaCl, 20 mM Tris-HCl (pH 8.0), 10 mM MgCl_2_ and 0.4 μM DRT3 activated complex. All reaction mixtures were incubated at 37 °C for 1 hours. dGTPase activity was determined using a Malachite Green Phosphate Detection Kit (Beyotime S0196S) according to the manufacturer’s instructions. The hydrolytic activities of DRT3 toward ATP, GTP, UTP, CTP, dATP, dTTP, dCTP, dGTP, dGDP and dGMP were evaluated by measuring the release of inorganic phosphate. To determine the *in vitro* enzymatic products, a 1 mL reaction mixture was prepared containing 0.5 mM dGTP, 100 mM NaCl, 20 mM Tris-HCl (pH 8.0), 10 mM MgCl₂ and 5 μM activated DRT3 complex. The reaction was incubated at 37 °C for 3 hours and terminated by heating at 95 °C for 5 min and then centrifuged at 15,000 g for 10 min at 4 °C. The supernatant was transferred to an Amicon Ultra-3 kDa centrifugal filter unit (Merck Millipore) and centrifuged at 12,000 g for 30 min at 4 °C. The filtrate was collected and subjected to separation on a 1 mL anion-exchange column (Resource Q, GE Healthcare) using a linear gradient of 0–2 M ammonium acetate at a flow rate of 4 mL/min, and nucleotide products were monitored by UV absorbance. The emerged product peak was collected, dried by a vacuum concentrator (SpeedVac), and then reconstituted for subsequent mass spectrometry analysis. dGTP and other standard samples were analyzed by the same procedure.

### Coimmunoprecipitation analysis

*E. coli* MG1655 strains harboring pACYC184-DRT3A-Strep/DRT3B-6×His or pACYC184-DRT3A/DRT3B-6×His together with pBAD-Bas63-088-6×His were grown overnight in LB containing 100 μg/mL ampicillin, 10 μg/mL tetracycline and 1% glucose. Overnight cultures were back-diluted 1:100 into 200 mL of LB without glucose and grown at 37 °C to an OD₆₀₀ of 0.4–0.6. Cells were induced with 0.2% arabinose for 2 hours at 37 °C and then pelleted by centrifugation at 6,000 g for 10 min at 4 °C. The supernatant was removed, and the pellet was resuspended in 5 mL of lysis buffer (20 mM Tris-HCl, pH 8.0, 150 mM NaCl). Cells were lysed using an Avestin EmulsiFlex-C3 homogenizer. The lysate was centrifuged at 20,000 g for 10 min at 4 °C, and 100 µL of the supernatant was collected as the input sample. The remaining supernatant was incubated with pre-washed Strep beads for 2 hours at 4 °C with rotation. The beads were washed three times with lysis buffer, and proteins were eluted with lysis buffer containing 10 mM biotin. The samples were boiled at 95 °C for 10 min, separated by 4–20% SDS-PAGE, and transferred to a 0.2 µm PVDF membrane. Anti-Strep and anti-His antibodies and HRP-conjugated goat anti-mouse IgG antibody (Sangon Biotech) were used at a 1:2,000 dilution, and blots were developed with Immobilon Western Chemiluminescent HRP Substrate (Merck Millipore). Blots were imaged using a ChempGel 7000 molecular imager (SageCreation Beijing, China). Images are representative of two independent experiments.

### Microscale thermophoresis (MST)

The purified DRT3 complex was fluorescently labeled using a Protein Labeling Kit RED-NHS (NanoTemper Technologies) according to the manufacturer’s instructions. Labeled DRT3 was kept at a constant concentration (20 nM) in MST buffer (20 mM Tris-HCl, pH 8.0, 150 mM NaCl). Wild-type Bas63-088 or the Bas63-088^R94C^ mutant was serially diluted (two-fold dilutions from 1.526 nM to 50 µM) and mixed with labeled DRT3. Samples were loaded into premium-treated capillaries and measured on a Monolith instrument (NanoTemper Technologies) at 25 °C using 30% LED power and medium MST power. Data were analyzed using MO. Affinity Analysis software. Data are representative of two independent experiments.

### Isothermal titration calorimetry (ITC)

ITC experiments were performed at 25 °C using a MicroCal VP-ITC calorimeter (Malvern Panalytical). Purified DRT3 complex and wild-type Bas63-088 or the Bas63-088R94C mutant were dialyzed extensively against ITC buffer (20 mM Tris-HCl, pH 8.0, 150 mM NaCl). The DRT3 complex (69 µM) was placed in the sample cell, and wild-type Bas63-088 or Bas63-088^R94C^ (218 µM) was loaded into the injection syringe. Each titration consisted of an initial 10 µL injection followed by 27 injections of 270 µL at 120s intervals, with a reference power of 15 µcal/s and a stirring speed of 307 rpm. Binding isotherms were analyzed using MicroCal VP-ITC Analysis software and fitted to a one-site binding model. Data are representative of three independent experiments.

### RNA cleavage assay *in vitro*

RNA cleavage reactions were performed in a 10 μL volume containing reaction buffer (25 mM Tris-HCl pH 7.5, 150 mM NaCl, 1 mM MgCl₂, 75 mM KCl) and either 200 nM 5′-6-FAM-labeled ssRNA or 500 ng of *E. coli* tRNAs (NEB, N6845S) as substrate. Reactions were initiated by adding 400 nM activated DRT3 complex and incubated at 37 °C for 30 min. Reactions were stopped by heating at 95 °C for 5 min and immediately placed on ice. Products were separated by electrophoresis on 12% denaturing polyacrylamide gels. For tRNA substrates, gels were stained with GelRed for 30 min before imaging. Gels were visualized using a Tanon 6100 Multi Imaging System (Tanon Science & Technology Co., Ltd., Shanghai, China). The RNA cleavage assays were repeated at least three times, and representative results are shown.

### RNA extraction and sequencing

*E. coli* MG1655 harbouring harboring pACYC184-DRT3A/DRT3B or pACYC184-DRT3A/DRT3B^R209A^ together with pBAD-Bas63-088 were grown at 37°C overnight in LB supplemented with 100 μg/mL ampicillin, and 10 μg/mL tetracycline and 1% glucose. Overnight cultures were diluted 1:100 into the same medium and grown to an OD600 of 0.4. Cells were then washed with clean LB and resuspended to the same volume with LB supplemented with 100 μg/mL ampicillin, and 10 μg/mL tetracycline and 0.2 % arabinose. The culture was then incubated at 37 °C with shaking for 2 hours. Total RNA was extracted using the Zymo Research Quick-RNA Bacterial Miniprep Kit with on-column DNase I treatment to retain RNAs larger than 17 nt and remove residual DNA. Small RNAs (17–200 nt) were enriched using the Zymo Research RNA Clean & Concentrator-5 Kit. To prepare RNA termini for downstream adapter ligation and library construction, enriched small RNAs were treated with T4 Polynucleotide Kinase (PNK, NEB, M0201S) for 30 min at 37 °C and with RNA 5′ Pyrophosphohydrolase (RppH, NEB, M0356S) for 30 min at 37 °C before library construction. Each treatment was followed by purification using the Zymo RNA Clean & Concentrator-5 Kit according to the manufacturer’s instructions. Libraries were prepared using the VAHTS Small RNA Library Prep Kit for Illumina V2 (NR811-01) and the VAHTS Small RNA Index Primer Kit for Illumina (N813) according to the manufacturer’s instructions, and sequenced as paired-end 150 bp reads (PE150) on an Illumina platform (Azenta).

### RNA sequencing data analysis

Raw reads were trimmed using fastp v0.23.2^48^ with automatic adapter detection and quality filtering disabled. Trimmed reads were then aligned to the *E. coli* K-12 MG1655 reference genome (NC_000913.3) using BWA-MEM v0.7.17^49^. For tRNA anticodon-loop cleavage analysis, tRNA genes were annotated using tRNAscan-SE v2.0.9^50^. Of the 89 predicted loci, 86 were retained after removing low-confidence hits, truncated genes and putative pseudogenes. To account for the high sequence similarity among tRNA genes and the resulting ambiguity in read assignment, trimmed reads were realigned to a tRNA-specific reference comprising the 86 tRNA body sequences and 20 nucleotides of genomic flanking sequence on each side using BWA-MEM. Reads with multiple equally optimal tRNA alignments were assigned fractional weights of 1/n, where n denotes the number of equally optimal alignments. The tRNA sequences with identical body sequences were consolidated into unique-sequence units (48 units), with coverage and read-end counts summed position-wise across member genes. Units lacking coverage in all samples of a comparison were excluded.

Read 5′ end coordinates were extracted from the sorted alignments. Nucleotide positions with a weighted local read depth of fewer than 20 in either sample of a comparison were excluded from fold change calculations. At each nucleotide position, the relative 5′ end frequency was calculated by dividing the weighted 5’ read-end count by the corresponding weighted local read depth, thereby accounting for differences in local sequencing coverage and tRNA abundance. Cleavage signals were calculated as the log2 (fold change) in relative 5′ end frequency between the treatment and corresponding control samples. To avoid undefined values during fold change calculation, a pseudocount of 1 × 10⁻³ was added to the relative 5′ end frequencies in both samples. Positional log2 fold change values were computed for each tRNA unit within a 13-nucleotide window encompassing the three anticodon nucleotides and five nucleotides on either side of the anticodon. Heatmaps were generated in R v4.5.3 using the ggplot2 v4.0.0 package. To better visualize cleavage sites, the colour scale was set to range from 0 to 3.

### Fluorescence microscopy

*E. coli* MG1655 cells containing pACYC184-DRT3A/DRT3B or pACYC184-DRT3A/DRT3B^R209A^ together with pBAD-Bas63-088 were grown in LB culture at 37 °C supplemented with 1% glucose. Overnight cultures were diluted 1:100 into fresh LB medium supplemented with 1% glucose and grown at 37 °C to an OD₆₀₀ of 0.4–0.6. Cells were collected and washed twice with fresh LB medium, then resuspended in fresh LB medium supplemented with 0.2% arabinose and incubated for 2 h at 37 °C. Cells were collected, washed twice with PBS, and incubated with FM 4-64 (1 μM) and DAPI (1 μM) for 30 minutes. Stained cells were mounted on agarose pads (1.2% agarose) and immediately covered with a coverslip. Samples were imaged using a Zeiss LSM 900 microscope.

## Acknowledgements

We thank the staff at Southern University of Science and Technology (SUSTech) Cryo-EM Center for assistance in data collection on the SUSTech Titan KRIOS cryo-electron microscope. We thank the staff at Metabolomics and Lipidomics Center in National Protein Science Facility, Tsinghua University for assistance in UPLC-MS data collection. N. J. is an investigator of SUSTech Institute for Biological Electron Microscopy.

## Author contributions

This work was supervised by N.J. *In vivo* and *in vitro* biochemical experiments were performed by Y.X., H.Q., X.S., Y.L., and W.W, the Cryo-EM sample preparation, data collection, processing, analysis and structure refinement were performed by H.Q., X.S., X.W. and J.Z. The high-throughput sequencing analysis was performed by W.H. The original draft was written by N.J. and Y.X. All authors contributed to reviewing and editing this manuscript.

## Data availability

The cryo-EM density maps have been deposited in the Electron Microscopy Data Bank (EMDB) under accession number EMD-81938 (DRT3-ncRNA complex in the resting state), EMD-81939 (DRT3-ncRNA complex in the elongation intermediate state), EMD-81940 (DRT3 complex in the duplex DNA-activated state) and EMD-81941 (DRT3 complex in the nucleotide-bound pre-activated state). The atomic coordinates have been deposited in the Protein Data Bank (PDB) with accession number 43KE (DRT3-ncRNA complex in the resting state), 43KF (DRT3-ncRNA complex in the elongation intermediate state), 43KG (DRT3 complex in the duplex DNA-activated state) and 43KH (DRT3 complex in the nucleotide-bound pre-activated state).

