## supplemental for "Duplex DNA converts an antiviral reverse transcriptase into a dGTPase-RNase"

* Corresponding author. E-mail: jian@sustech.edu.cn (N.J.)


The PDF file includes:
Extended data Fig 1-9
Table S1

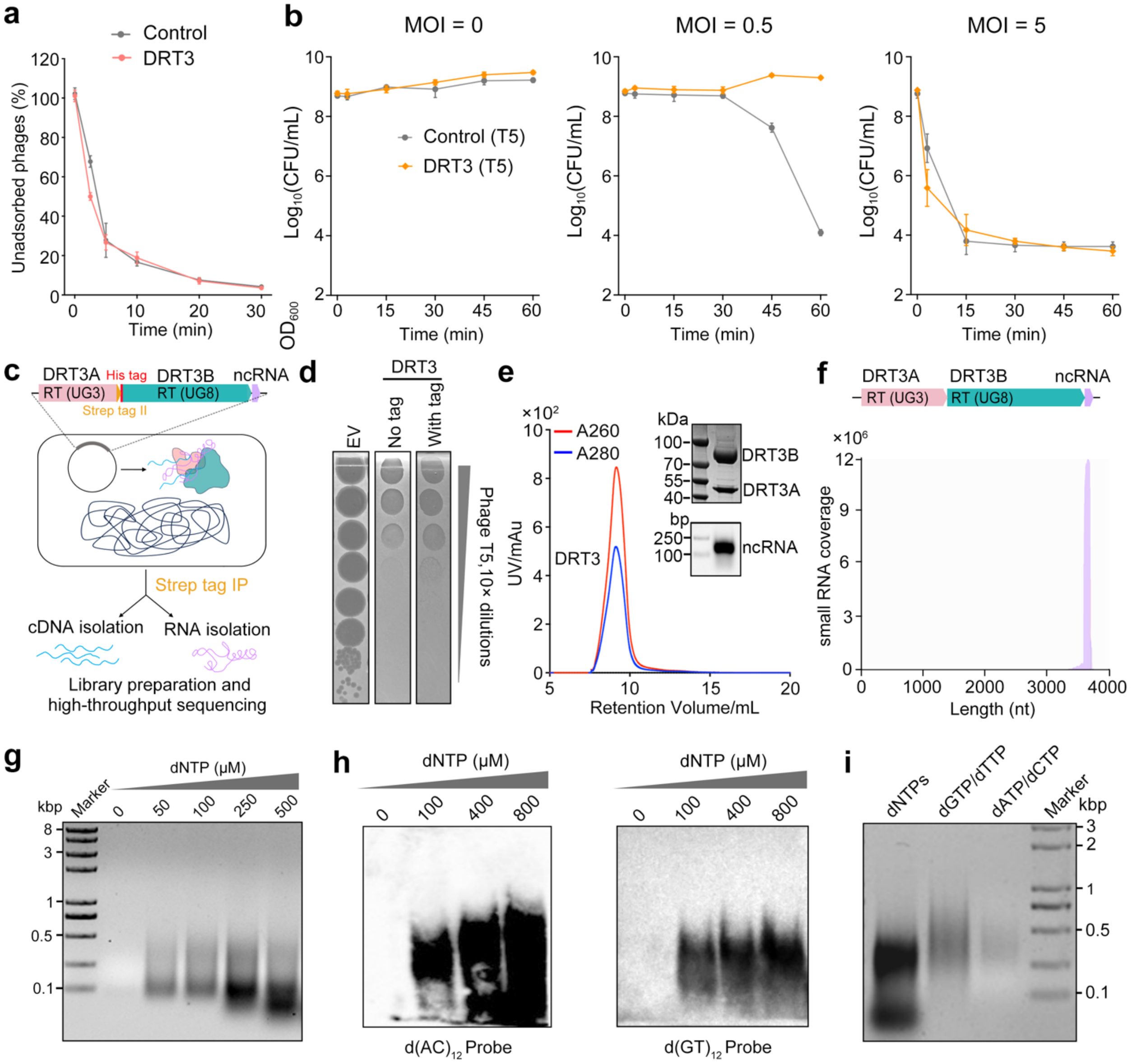



**Extended data Fig 1. DRT3 synthesizes complementary poly(GT) and poly(AC) DNA strands.** **a**, Adsorption of phage T5 to *E. coli* cells carrying the empty vector or the DRT3 system. **b**, Survival of *E. coli* MG1655 carrying the empty vector or the DRT3 system following infection with phage T5 at the indicated MOIs, determined by colony-forming units (CFUs) 60 min after infection. **c**, Schematic of the RIP–seq and cDIP–seq strategies used to identify the RNA template and DNA products associated with DRT3. **d**, Effects of His and Strep-tag fusion on DRT3-mediated antiphage activity. Images are representative of three independent biological replicates. **e**, Size-exclusion chromatography (SEC) profile of the DRT3–ncRNA complex. Insets, SDS–PAGE analysis of the purified complex and the associated ncRNA. **f**, RIP–seq coverage across the ncRNA locus downstream of *drt3b*. **g**, *In vitro* DNA synthesis by the DRT3 complex in the presence of the indicated concentrations of mixed dNTPs. **h**, Southern blot analysis of *in vitro* DNA synthesis products using 3′-biotinylated 24-nt poly(AC) or poly(GT) probes. **i**, *In vitro* DNA synthesis by DRT3 in the presence of all four dNTPs, dATP/dCTP, or dGTP/dTTP. Data in a and b are mean ± s.d. from three independent biological replicates. Images in g–i are representative of at least two independent experiments with similar results.

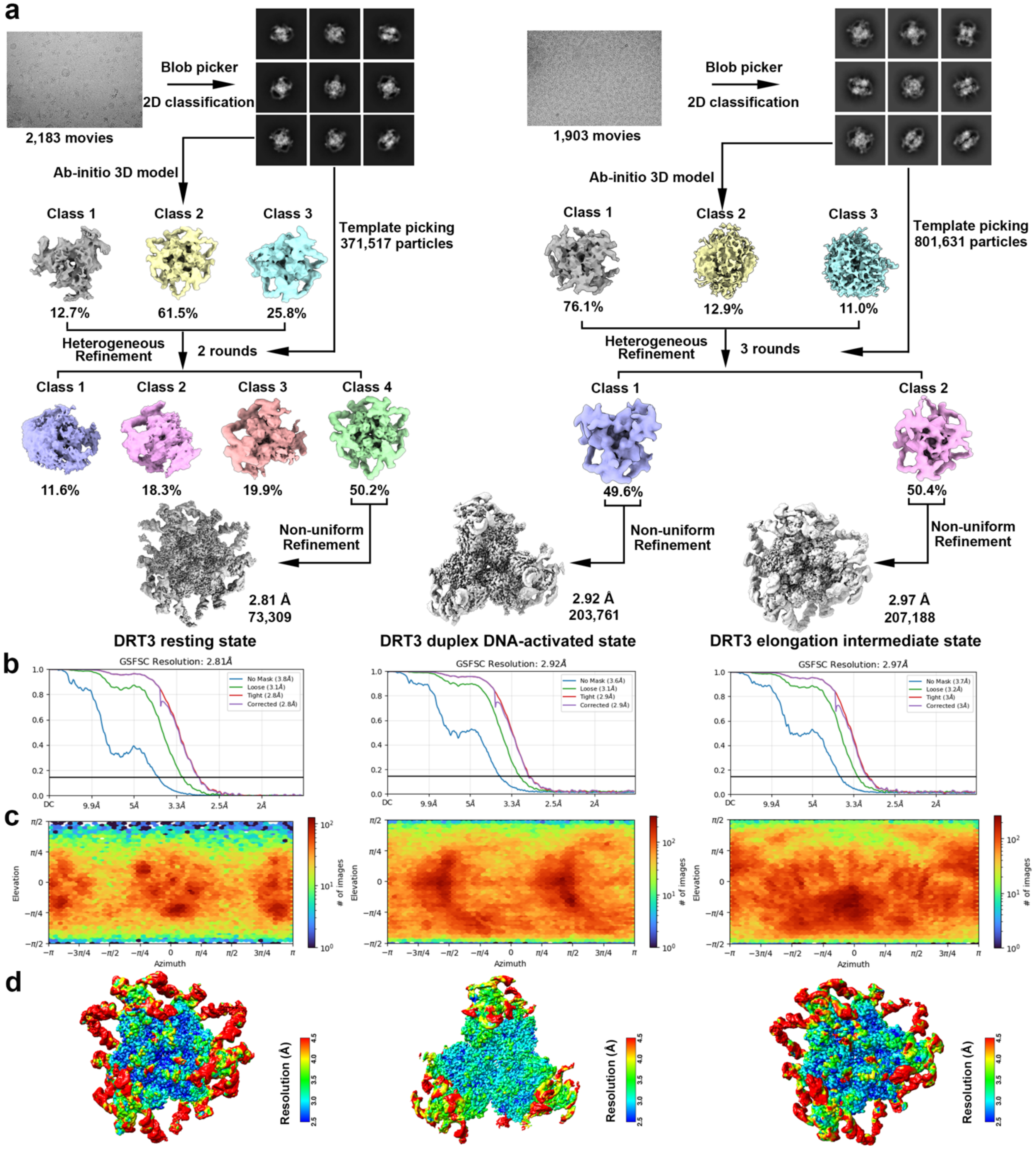


**Extended data Fig 2. Cryo-EM reconstruction of the DRT3-ncRNA complex. a**, Cryo-EM image-processing workflow for reconstruction of the DRT3–ncRNA complex. **b**, Gold-standard Fourier shell correlation (FSC) curve of the final DRT3–ncRNA reconstruction. **c**, Angular distribution of particle orientations used for the final reconstruction. **d**, Cryo-EM density map of the DRT3–ncRNA complex colored according to local resolution.

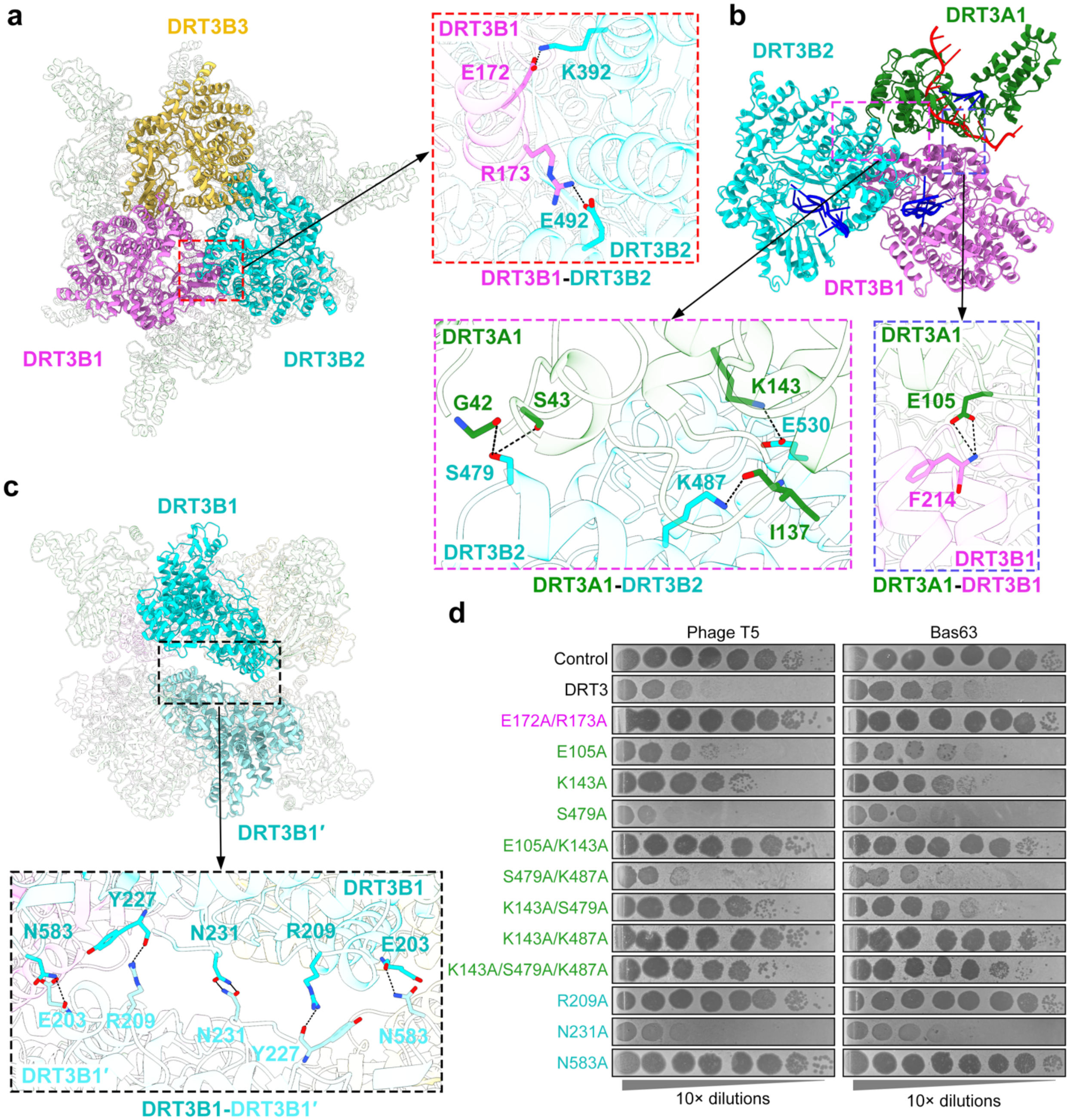


**Extended data Fig 3. Oligomerization of the DRT3-ncRNA complex is essential for its antiphage activity.** **a**, Interactions at the DRT3B trimer interface. **b**, Interactions at the DRT3A–DRT3B interfaces. **c**, Interactions at the inter-layer DRT3B–DRT3B′ interfaces. **d**, Antiphage activities of wild-type DRT3 and interface mutants. Images are representative of three independent biological replicates.

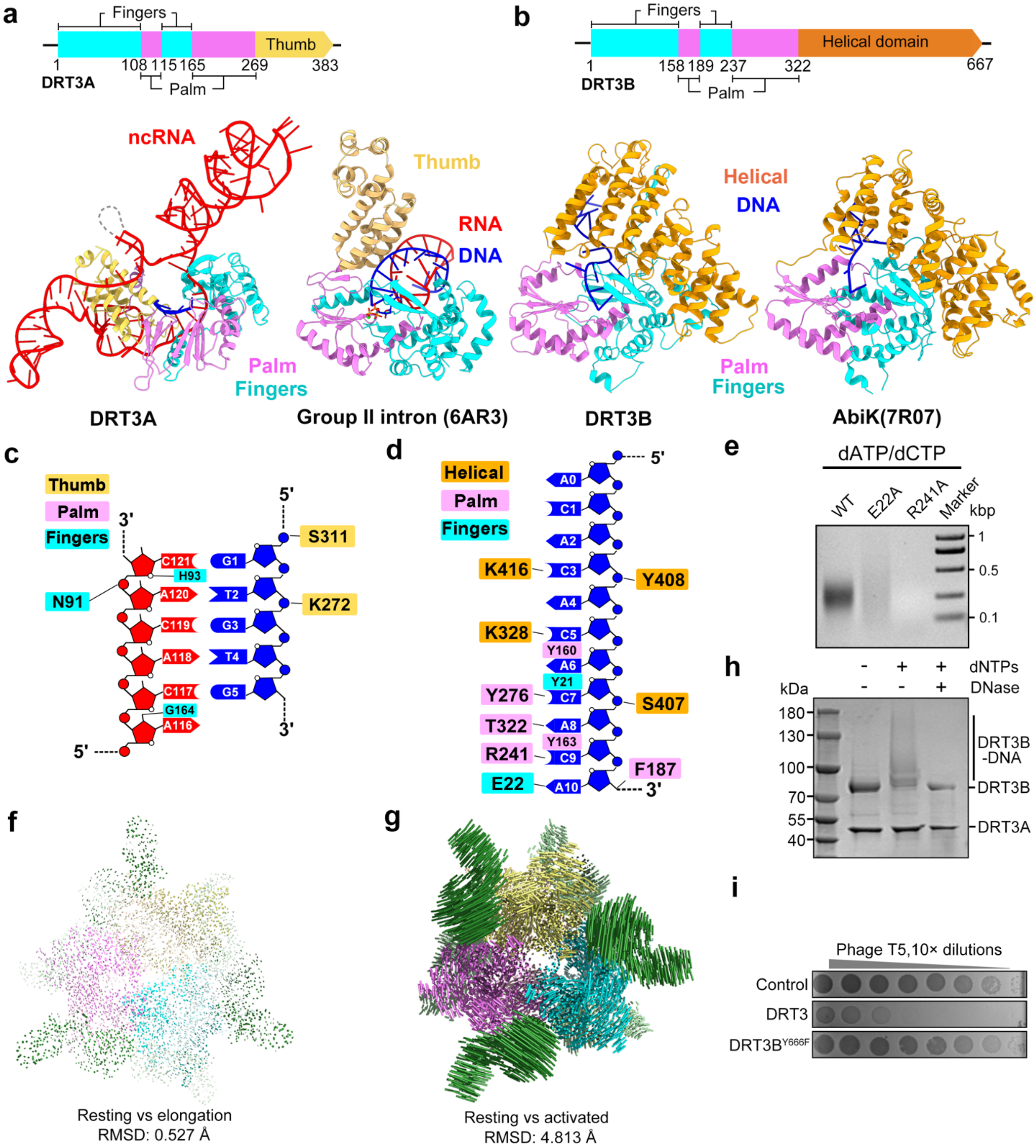



**Extended data Fig 4. Structural comparison of DRT3 with related reverse transcriptases.** **a**, Structural comparison of DRT3A with the *Geobacillus stearothermophilus* group II intron reverse transcriptase (PDB 6AR3). **b**, Structural comparison of DRT3B with AbiK (PDB 7R07). **c**, Close-up view of the DRT3A catalytic site showing the interactions between DRT3A and the associated ncRNA or cDNA. **d**, Close-up view of the DRT3B catalytic site showing showing the interactions between DRT3B and the associated cDNA. **e**, *In vitro* DNA synthesis by wild-type DRT3 and the E22A and R241A mutants in the presence of dATP/dCTP. Image is representative of two independent experiments with similar results. **f**, Structural comparison of the DRT3 elongation intermediate and resting state. Vector length correlates with the domain movement scale. Superposition of the six DRT3B subunits yielded an RMSD of 0.527 Å over all Cα atoms. **g**, Structural comparison of the duplex DNA-activated and resting states. Vector length correlates with the domain movement scale. Superposition of the six DRT3B subunits yielded an RMSD of 4.813 Å over all Cα atoms. **h**, SDS–PAGE analysis of the DRT3 complex following incubation with dNTPs. A slower-migrating DRT3B–DNA adduct is observed in the absence of DNase treatment. Image is representative of one experiment. **i**, Antiphage activities of wild-type DRT3 and Y666 mutant. Images are representative of three independent biological replicates.

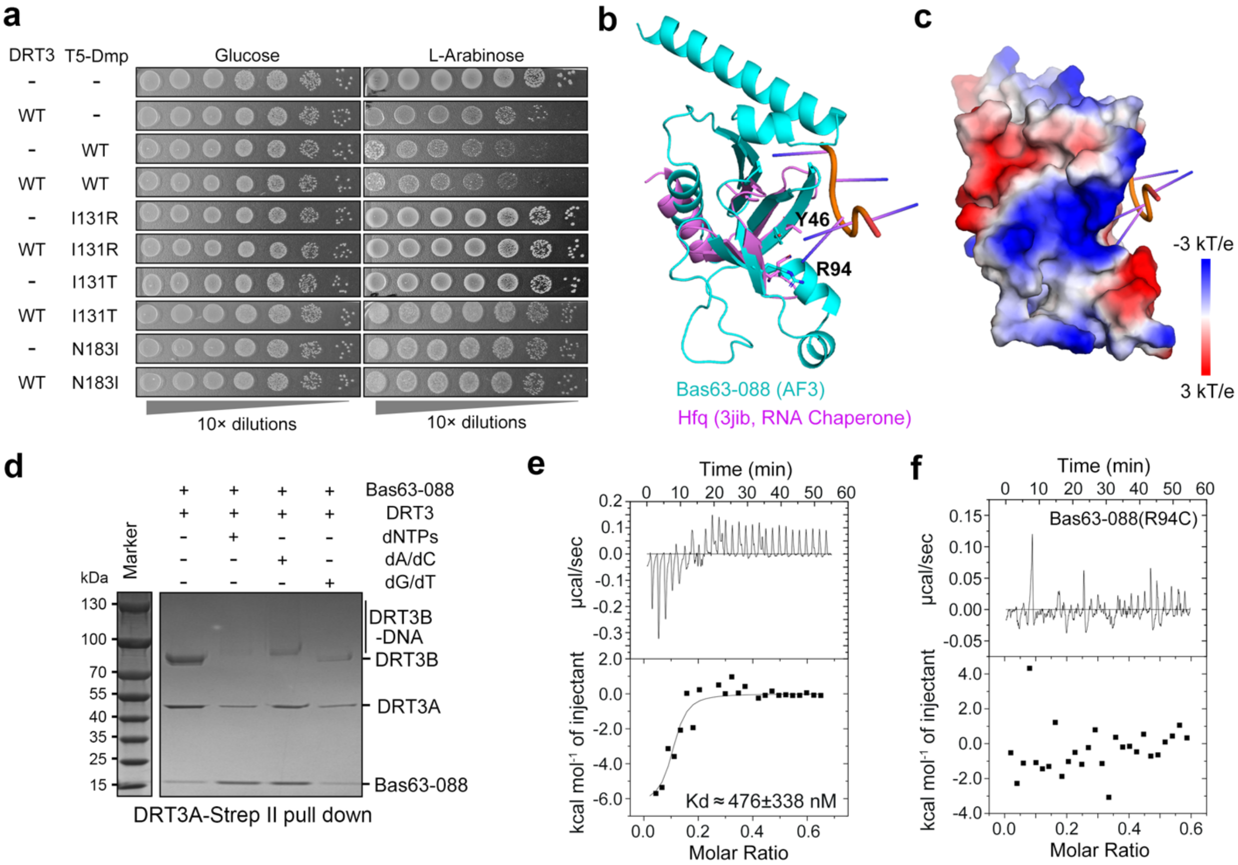


**Extended data Fig 5. Bas63-088 activates DRT3-mediated immunity.** **a**, Serial dilution growth assays of *E. coli* cells carrying the DRT3 system together with the indicated phage proteins expressed from an arabinose-inducible promoter. Data are representative of two independent experiments. **b**, Structural comparison of the AlphaFold3-predicted Bas63-088 protein with the RNA chaperone Hfq (PDB 3JIB). Residues mutated in phage escape variants are indicated. **c**, Electrostatic surface representation of Bas63-088 showing a positively charged putative nucleic acid-binding surface. **d**, Pull-down assays of Bas63-088 with Strep II-tagged DRT3A in the absence or presence of the indicated dNTP mixtures. A slower-migrating DRT3B–DNA adduct was observed, resulting from covalent attachment of the synthesized cDNA. Data is representative of two independent experiments with similar results. **e, f**, Isothermal titration calorimetry (ITC) analysis of the interaction between the DRT3 complex and wild-type Bas63-088 or the R94C mutant. Wild-type Bas63-088 bound DRT3 with high affinity (Kd = 476 ± 338 nM), whereas the R94C mutant showed no detectable binding. Data are representative of two independent experiments.

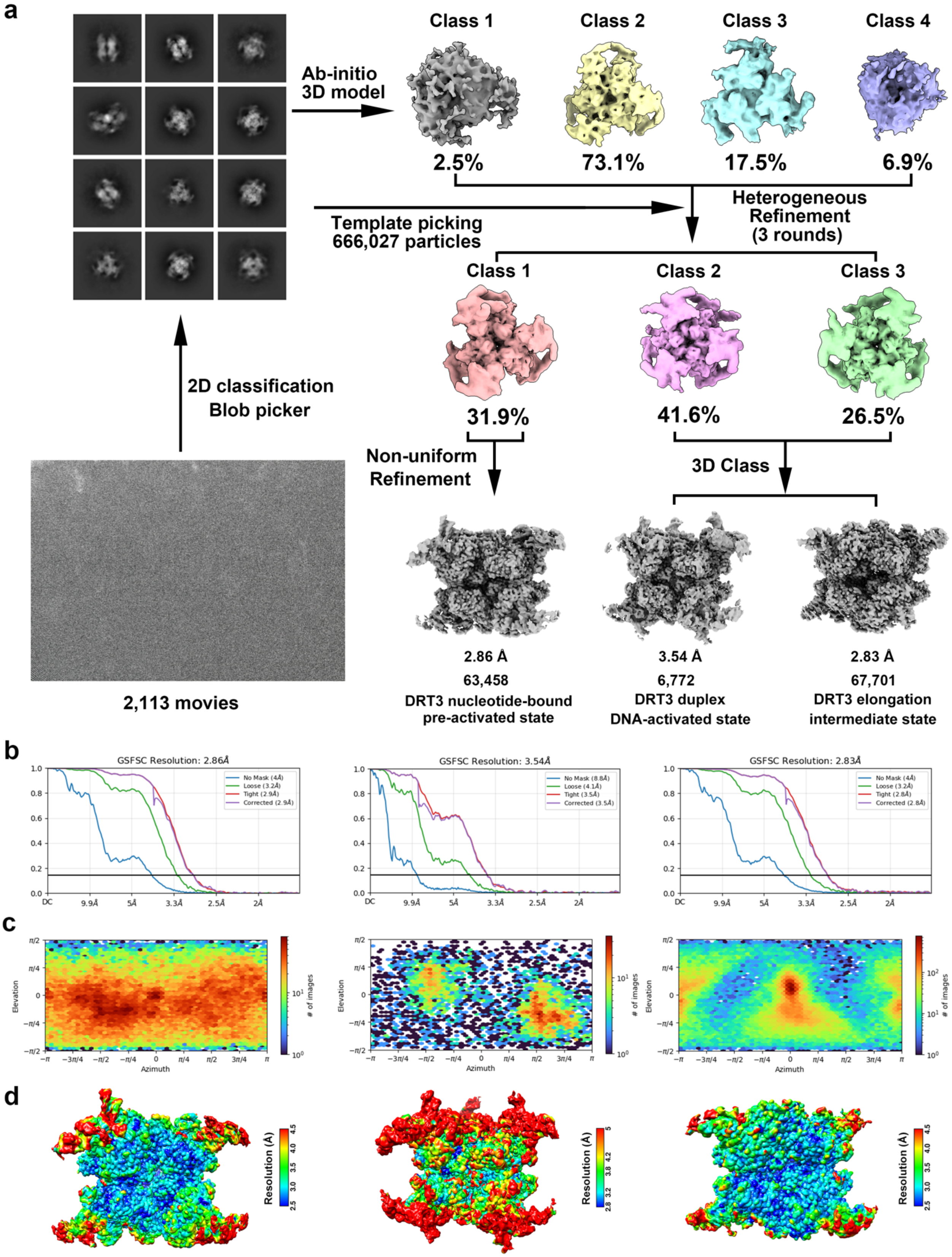

a
Ab-initio 3D model
Class 1
2.5%
Class 2
73.1%
Class 3
17.5%
Class 4
6.9%
Template picking
666,027 particles
Heterogeneous Refinement (3 rounds)
Class 1
31.9%
Class 2
41.6%
Class 3
26.5%
2D classification
Blob picker
2,113 movies
Non-uniform Refinement
3D Class
2.86 Å
63,458
DRT3 nucleotide-bound pre-activated state
3.54 Å
6,772
DRT3 duplex DNA-activated state
2.83 Å
67,701
DRT3 elongation intermediate state
b
GSFSC Resolution: 2.86Å
No Mask (4Å)
Loose (3.2Å)
Tight (2.9Å)
Corrected (2.9Å)
1.0 0.8 0.6 0.4 0.2 0.0
DC 9.9Å 5Å 3.3Å 2.5Å 2Å
GSFSC Resolution: 3.54Å
No Mask (8.8Å)
Loose (4.1Å)
Tight (3.5Å)
Corrected (3.5Å)
1.0 0.8 0.6 0.4 0.2 0.0
DC 9.9Å 5Å 3.3Å 2.5Å 2Å
GSFSC Resolution: 2.83Å
No Mask (4Å)
Loose (3.2Å)
Tight (2.8Å)
Corrected (2.8Å)
1.0 0.8 0.6 0.4 0.2 0.0
DC 9.9Å 5Å 3.3Å 2.5Å 2Å
c
Elevation
π/2 π/4 0 −π/4 −π/2
Azimuth
−π −3π/4 −π/2 −π/4 0 π/4 π/2 3π/4 π
# of images
$10^1$ $10^0$
Elevation
π/2 π/4 0 −π/4 −π/2
Azimuth
−π −3π/4 −π/2 −π/4 0 π/4 π/2 3π/4 π
# of images
$10^1$ $10^0$
Elevation
π/2 π/4 0 −π/4 −π/2
Azimuth
−π −3π/4 −π/2 −π/4 0 π/4 π/2 3π/4 π
# of images
$10^2$ $10^1$ $10^0$
d
Resolution (Å)
4.5 4.0 3.5 3.0 2.5
Resolution (Å)
5 4.2 3.8 3.2 2.8
Resolution (Å)
4.5 4.0 3.5 3.0 2.5

**Extended data Fig 6. Cryo-EM reconstruction of the DRT3 complex following sequential incubation with dNTPs and Bas63-088. a,** Cryo-EM image-processing workflow for reconstruction of the DRT3 complex following sequential incubation with Bas63-088 and dNTPs. **b**, Gold-standard Fourier shell correlation (FSC) curve of the final cryo-EM reconstruction. **c**, Angular distribution of particle orientations used for the final reconstruction. **d**, Cryo-EM density map of the Bas63-088-treated DRT3 complexes colored according to local resolution.

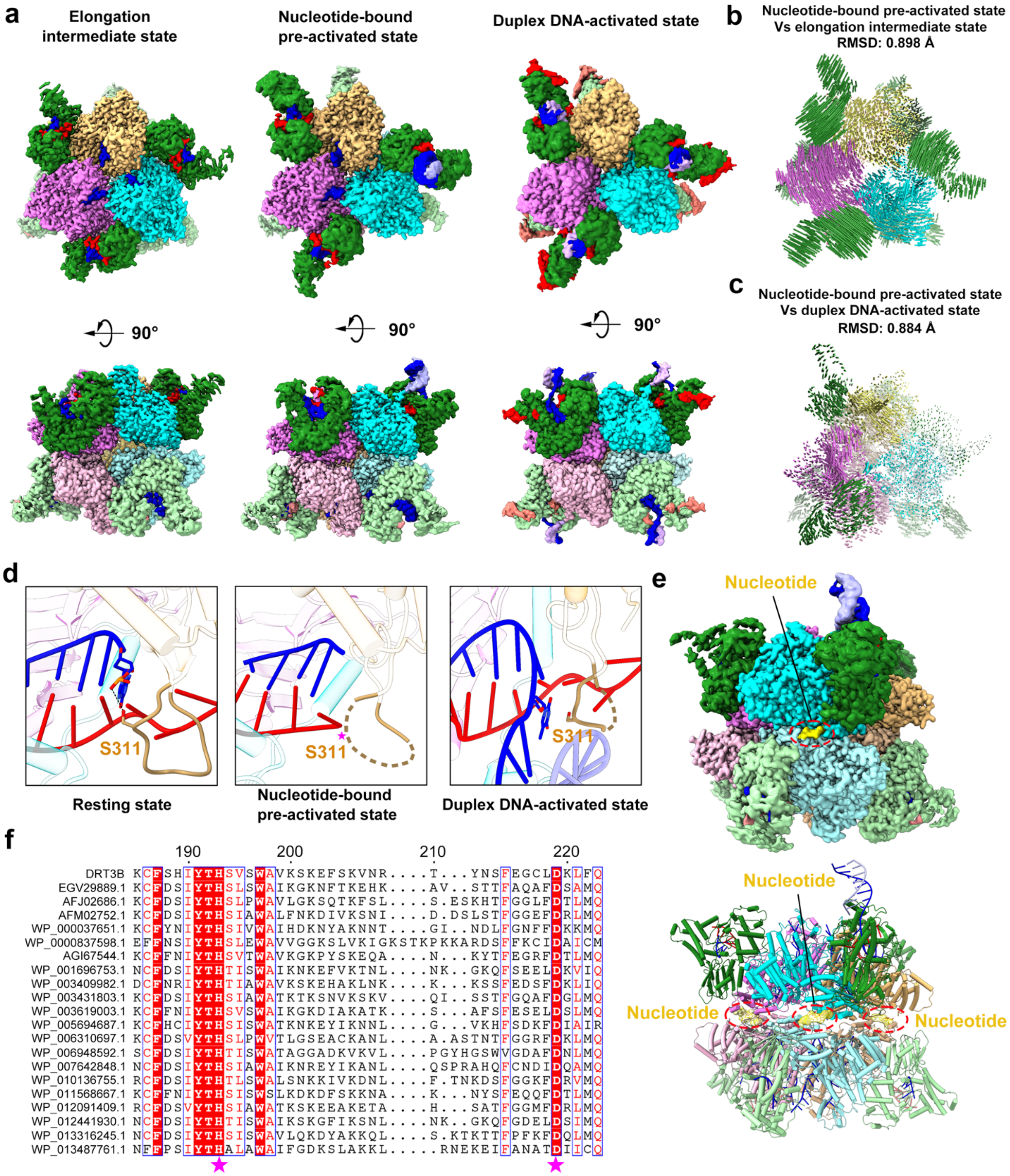


**Extended data Fig 7. Structural comparison of the DRT3 complex in the nucleotide-bound pre-activated state.** **a,** Surface and ribbon views of the cryo-EM structure of the elongation intermediate state, nucleotide-bound pre-activated state and duplex DNA-activated state following sequential incubation with dNTPs and Bas63-088. **b,** Structural superposition of the nucleotide-bound pre-activated and elongation intermediate states. Superposition of the six DRT3B subunits yielded an RMSD of 0.898 Å over all Cα atoms. Vector length correlates with the domain movement scale. **c,** Structural superposition of the nucleotide-bound pre-activated and DNA-bound activated states. Superposition of the six DRT3B subunits yielded an RMSD of 0.884 Å over all $C\alpha$ atoms. Vector length correlates with the domain movement scale. **d,** Close-up views of the DRT3A catalytic site in the resting, nucleotide-bound pre-activated and duplex DNA-bound activated states, showing release of the 5′ end of the poly(GT) DNA. **e,** Surface and ribbon views of the nucleotide-bound pre-activated state showing the nucleotide-bound DRT3B catalytic site. **f**, Multiple sequence alignment of DRT3B homologs showing conservation of residues surrounding the dGTPase active site. Conserved residues are highlighted in red. The conserved catalytic residues H193 and D219 for dGTP hydrolysis are indicated by magenta stars.

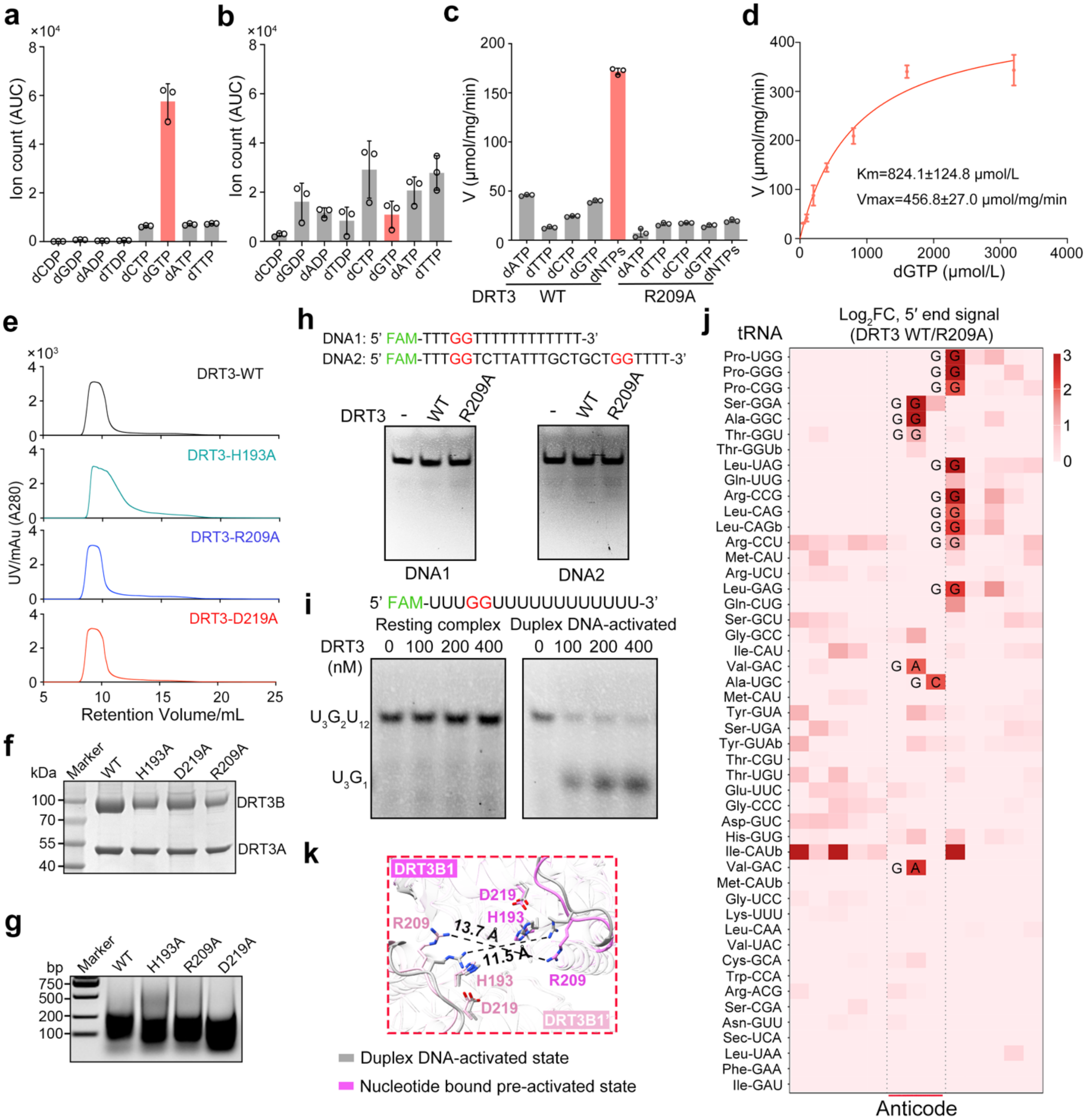


**Extended data Fig 8. DRT3 hydrolyze dGTP and cleave GG-prefering RNA. a**, LC–MS/MS analysis identifying the nucleotide bound to the DRT3 complex following sequential incubation with dNTPs and Bas63-088. **b**, LC–MS/MS analysis identifying the nucleotide bound to the DRT3 following incubation with dNTPs. **c**, Malachite green assays measuring hydrolysis of the indicated dNTPs by the DRT3 or the R209A mutant complex. **d**, Enzyme activity curve of duplex DNA-activated DRT3 complex. Reaction rates (V) were measured at dGTP concentrations ranging from 0 to 3600 μM, with Pi release represented in μmol/mg/min. The red curve represents the fitted Michaelis-Menten data. Km and Vmax values are reported as mean ± s.d., n = 3 replicates. **e**, Size-exclusion chromatography (SEC) profile of the WT DRT3–ncRNA complex and its mutants. **f**, SDS–PAGE analysis of the purified DRT3 complex and its mutants. **g**, *In vitro* DNA synthesis by the DRT3 complex and its mutants in the presence of the mixed dNTPs. **h**, Cleavage of DNA substrates by the activated DRT3 complex or

R209A mutant. **i**, Cleavage of RNA substrate by resting or the activated DRT3 complex. **j**, Heatmaps show the corresponding signals for individual annotated *E. coli* tRNAs from the *in vitro* tRNA cleavsge assay. Sequences include the anticodon and five nucleotides upstream and downstream. The map was coloured by the average $\log_2$ fold change in 5′-end CPM signal between DRT3 and $DRT3^{R209A}$ mutant samples. Images in f, h and i are representative of three independent experiments with similar results. **k**, Structural comparison of the nucleotide-bound pre-activated and duplex DNA-activated states showing reconstruction of the composite dGTP-binding site and convergence of the two R209 residues. Data in a–d are shown as individual data points with mean ± s.d. from three independent biological replicates. For fig. f-g, data are representative of one experiment. For fig. h and i, are representative of two independent experiments.

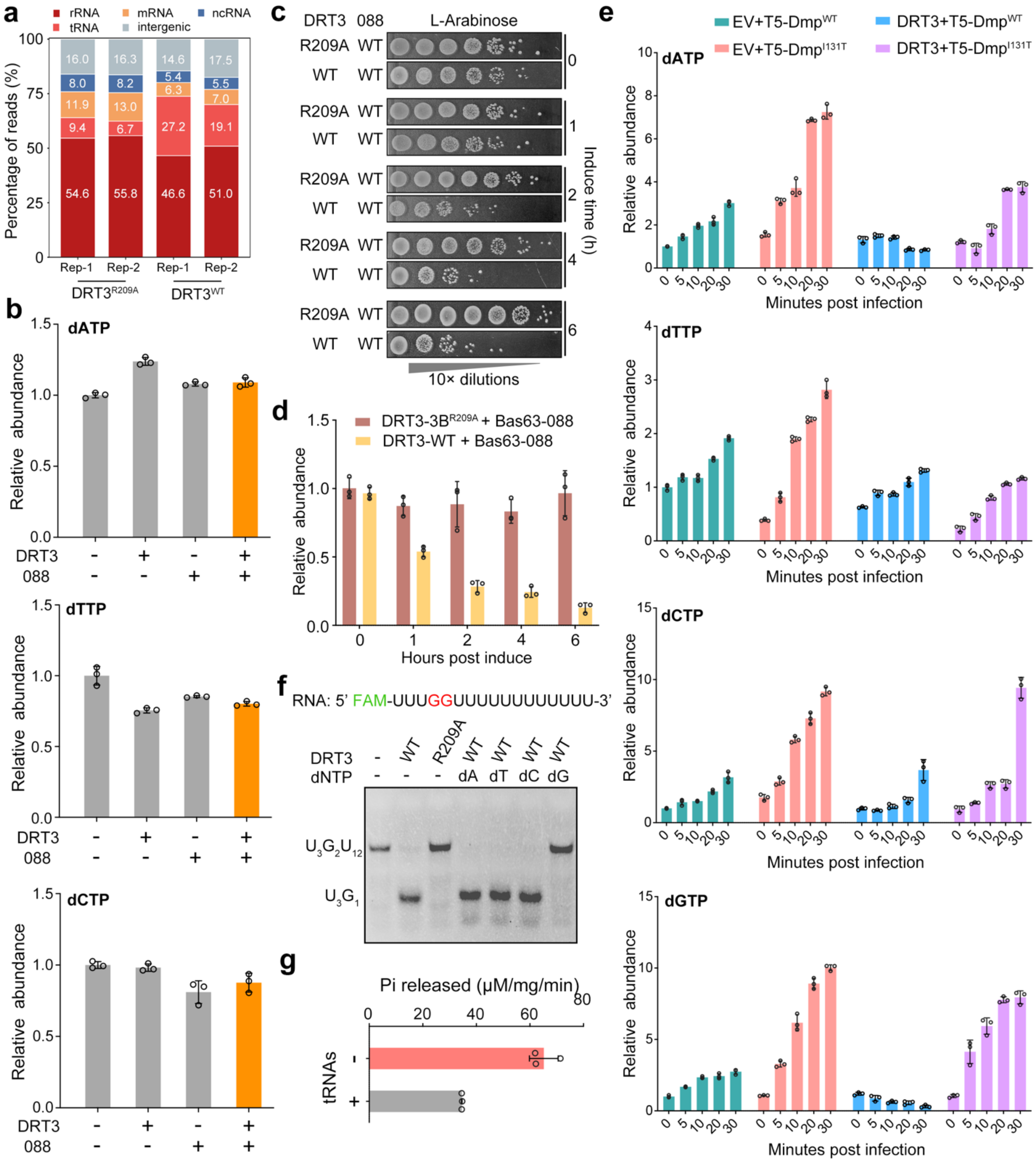


**Extended data Fig 9. DRT3 selectively depletes intracellular dGTP *in vivo*.** **a**, Fraction of different annotated RNA types in the sRNA sequencing. **b**, Intracellular concentrations of dATP, dCTP and dTTP in *E. coli* expressing DRT3, Bas63-088 or both. Cells were grown to mid-log phase in LB medium, induced with arabinose for 4 h. **c**, Intracellular concentrations of dGTP in *E. coli* expressing WT DRT3 or the R209A mutant following infection with wild-type T5. **c**, Serial-dilution growth assays of E. coli cells co-expressing wild-type DRT3 or the R209A mutant with Bas63-088 under an arabinose-inducible promoter, at the indicated time points after induction. **d**, Intracellular dGTP levels in E. coli cells co-expressing wild-type DRT3 or the R209A mutant with Bas63-088, measured at the indicated time points after induction. **e**, Intracellular concentrations of dGTP dATP, dCTP and dTTP in *E. coli* following infection with wild-type T5 or the *dmp* escape mutant. For ease of comparison, the dGTP group is the same dataset as that in Fig. 6e of the main text. **f**, Analysis of *in vitro* cleavage of linear RNA by DRT3 or its mutant variants in the absence or presence of the indicated nucleotides (2 mM). **g**, Malachite green assays measuring hydrolysis of dGTP by the purified duplex DNA-bound DRT3 complex in the absense or the presense of tRNAs.For Fig.b, ,d, e and g. individual data points, mean and s.d. from three independent biological replicates are shown.

**Extended Data Table 1. Cryo-EM data collection, refinement and validation statistics**

| | DRT3 resting state | DRT3 elongation intermediate state | DRT3 duplex DNA-activated state | DRT3-nucleotide-bound pre-activated state |
|---|---|---|---|---|
| **Data collection and processing** | | | | |
| Magnification | 105,000 | 105,000 | 105,000 | 105,000 |
| Voltage (keV) | 300 | 300 | 300 | 300 |
| Electron exposure ($e^-/Å^2$) | 50 | 50 | 50 | 50 |
| Defocus range (μm) | 1.5 to 2.5 | 1.5 to 2.5 | 1.5 to 2.5 | 1.5 to 2.5 |
| Pixel size (Å) | 0.827 | 0.827 | 0.827 | 0.827 |
| Symmetry imposed | C1 | C1 | C1 | C1 |
| Initial particle images (no.) | 371,517 | 907,002 | 907,002 | 1,649,338 |
| Final particle images (no.) | 73,309 | 207,188 | 203,761 | 63,458 |
| Map resolution (Å) | 2.81 | 2.97 | 2.92 | 2.86 |
| FSC threshold | 0.143 | 0.143 | 0.143 | 0.143 |
| Map resolution range (Å) | 1.654-999 | 1.654-999 | 1.654-999 | 1.654-999 |
| **Refinement** | | | | |
| Initial model used (PDB code) | *AlphaFold 3* | *AlphaFold 3* | *AlphaFold 3* | *AlphaFold 3* |
| Model resolution (Å) | 3.21 | 3.36 | 2.92 | 2.23 |
| FSC threshold | 0.5 | 0.5 | 0.5 | 0.5 |
| Map sharpening *B* factor ($Å^2$) | 54.8 | 65.7 | 67.9 | 47.7 |
| Map Correlation Coefficient | 0.87 | 0.66 | 0.81 | 0.77 |
| **Model composition** | | | | |
| Non-hydrogen atoms | 68,015 | 69,954 | 58,938 | 54,434 |
| Protein residues | 6,246 | 6,335 | 6,079 | 6,257 |
| Nucleotides | 771 | 821 | 397 | 129 |
| ***B* factor ($Å^2$)** | | | | |
| Protein | 46.62 | 66.36 | 48.94 | 88.08 |
| Nucleotides | 260.08 | 63.01 | 159.02 | 152.56 |
| **R.m.s. deviations** | | | | |
| Bond lengths (Å) | 0.005 | 0.004 | 0.006 | 0.004 |
| Bond angles (°) | 0.691 | 0.716 | 0.901 | 0.768 |
| **Validation** | | | | |
| MolProbity score | 1.72 | 2.21 | 1.88 | 2.01 |
| Clash score | 8.98 | 11.07 | 7.64 | 11.23 |
| Poor rotamers (%) | 1.19 | 5.38 | 2.10 | 5.52 |

| | | | | |
|---|---|---|---|---|
| **Ramachandran plot** | | | | |
| Favored (%) | 96.90 | 95.51 | 96.61 | 96.29 |
| Allowed (%) | 2.81 | 4.49 | 3.33 | 3.71 |
| Disallowed (%) | 0.29 | 0.00 | 0.06 | 0.00 |
| **EMDB** | EMD-81938 | EMD-81939 | EMD-81940 | EMD-81941 |
| **PDB** | 43KE | 43KF | 43KG | 43KH |
